# Graphs of Literature Knowledge produced with LLMs unlock decades of research on the filamentous fungus *Podospora anserina*

**DOI:** 10.64898/2026.12.18.774469

**Authors:** Anakim Gualdoni, Pierre Grognet, Fabienne Malagnac, Thomas Denecker, Gaëlle Lelandais

## Abstract

**Background:** A comprehensive understanding of existing literature is essential for developing critical and innovative thinking. The emergence of Large Language Models (LLMs) marks a significant shift in how scientific literature can be accessed and analysed: beyond saving time, they enable broader searches and unexpected discoveries, less influenced by the researcher’s preconceptions.

**Methods:** In this work, we present a bioinformatics workflow that builds Graphs of Literature Knowledge (GLKs) from published papers. Article metadata are first retrieved from bibliographic databases. Raw texts are then processed by an LLM through a three-step procedure: (1) rewriting original texts into simple, declarative “statements”; (2) extracting scientific terms of interest (“entities”) from these statements; and (3) linking entities whose semantic similarity in the LLM latent space exceeds a given threshold.

**Results:** We applied this strategy to a corpus of 70 references on the model fungal species *Podospora anserina.* More than 1,200 statements were formulated, yielding around 2,000 entities and 222 semantic connections, revealing thematic overlaps between articles from different times and research teams. We illustrate use of the GLK with two approaches: the first is "top-down", selecting related articles and analysing the entities connecting them, and the second "bottom-up" approach, choosing an entity and exploring its neighbourhood.

**Conclusion:** Overall, GLK provides a free, customisable system that automates mechanical literature synthesis, while keeping human critical thinking at the core of scientific investigation. The complete workflow and dataset are publicly available to support broader applications across diverse scientific fields.

## Introduction

Bibliographic research is a key part of what scientists do. Comprehensive exploration and understanding of existing literature on a given subject are indeed a prerequisite for developing critical and innovative thinking on that subject. In accordance with the principle of "standing on the shoulders of giants", literature reviews enable researchers to build upon established knowledge to develop new and original insights.

In this context, the emergence of Large Language Models (LLMs) represents a significant shift in how the scientific literature can be accessed and studied. Tools such as Consensus (1), LitLLM (2) or Open Scholar (3) have become powerful assistants (see (4) for a review) for exploring the ocean of references, a constantly moving target as new discoveries are added and updated. Beyond simply saving time, using them allows for broader searches and unexpected discoveries that are less influenced by the preconceptions of the person conducting the review of the literature. This helps scientists, who are specialists in a given field, to reach beyond the narrow perspective in which they can sometimes find themselves trapped.

While the selection of texts is a critical step, it is only the first step in a rigorous study of the literature (5). Reading articles carefully is then a laborious but essential task, helping to understand and assimilate past knowledge, identifying its strengths and weaknesses, and thereby fuels future discoveries. But without an effective note-taking strategy, newly acquired information is quickly forgotten (6, 7). Furthermore, connecting concepts and ideas scattered across various articles written by different scientists at different times is critical for developing a comprehensive and realistic view of the subject under study. Once again, digital tools can be useful for extracting data during the reading process, summarising and unifying the collected information on a subject, sharing this information with others, and uncovering new associations between initially unrelated ideas. Graph-based data structures thus emerge as powerful computational solutions (8). By representing pieces of information as nodes and their interconnections as edges, graphs transform fragmented information into an interconnected knowledge network.

In that respect, “knowledge graphs” (KG) represent an ideal way to organize heterogeneous data. Popularised by Google in 2012 (9, 10), the general idea was to structure originally dispersed and diverse web information into a semantic network where entities and their relationships are explicitly connected, hence enabling search engines to better interpret query intent, rather than simply matching keywords. Importantly, an ontology serves as a foundation layer Knowledge Graph (11). By definition, an ontology is a shared vocabulary used to represent and annotate information within a domain, thereby reducing ambiguity and improving data management to help development of powerful software systems (12). A relevant ontology is the semantic backbone on which knowledge graph construction, integration, and downstream reasoning are built. Still, while the rigorous structure of KGs is their primary strength, it simultaneously acts as a significant bottleneck. The extreme complexity and effort required to define and maintain these ontologies often severely limit their scalability and widespread adoption (13).

Numerous studies related to the creation of KGs have been presented in the literature (see (13) for a review). While early adoption was often associated with high-profile, large-scale platforms like Google or Wikipedia (9), the utility of KGs extends far beyond these emblematic use cases to include more routine, everyday applications. Fundamentally, these structures fulfill two main functions. The first concerns knowledge exploration. By linking entities in a structured way, KGs allow users to start with any given piece of information and quickly navigate the graph to gather all its connections to other facts in a semantically explicit manner. Thus, they significantly facilitate the discovery of hidden or non-obvious relationships between concepts, which is fundamental for applications such as semantic search (14), recommendation systems (15) and the analysis of complex networks (16). The second function pertains to the visualization of complex data. Once created, KGs provide a broader overview of the system, thereby facilitating its study as a whole. This external perspective makes it possible to unify vast amounts of knowledge, initially scattered across multiple sources, into a single, coherent structure that reveals the complete map of information (13).

In the present study, we introduce Graphs of Literature Knowledge (GLKs), a specialized adaptation of Knowledge Graphs designed to bridge the gap between complex, ontology-driven systems and simple keyword-based metadata. Unlike traditional KGs that rely on comprehensive, pre-defined ontologies, GLKs operate with a partial, domain-specific ontology tailored to scientific publications and focusing exclusively on describing articles and their authors. All other entities are automatically extracted from raw texts and integrated into GLKs using Large Language Models (LLMs). This enables a flexible yet structured representation to be created without the need for exhaustive manual curation. This approach offers a pragmatic compromise: it retains the semantic richness of KGs while avoiding the scalability limitations of full ontologies. It was implemented as a workflow called GLK and applied to a corpus of 70 references related to *Podospora anserina*, the model species used in our biology research laboratory. As a well-established model organism for studying fungal genetics and development, this species has generated a substantial corpus of literature. The resulting GLKs provide a comprehensive, structured overview of the current state of knowledge, serving as a robust resource to guide and accelerate future research directions in this field.

## Materials and Methods

### Technical details of the GLK workflow

#### Implementation

The GLK workflow is implemented in Python (v.3.15.3) and orchestrated using CocoIndex^1^ (v.1.0.16), starting from the download of scientific articles (input data) to the storage of the inferred GLK (output data), ready for further exploration with Neo4j (v.6.2.0).

#### Main steps

A schematic representation of the procedure developed to convert a corpus of scientific articles into a GLK is presented **Figure 1**. From a technical perspective, the critical steps in the GLK workflow are: 1. Select the file format for the input articles; 2. Retrieve metadata *via* querying databases; 3. Retrieve raw texts for analysis using language models; 4. Define a prompt independently of the choice of the language model ; 5. Search for semantic similarities between extracted entities and normalize ; Finally, 6. Store the GLK for later use. Each step is detailed below.

**Figure 1:**
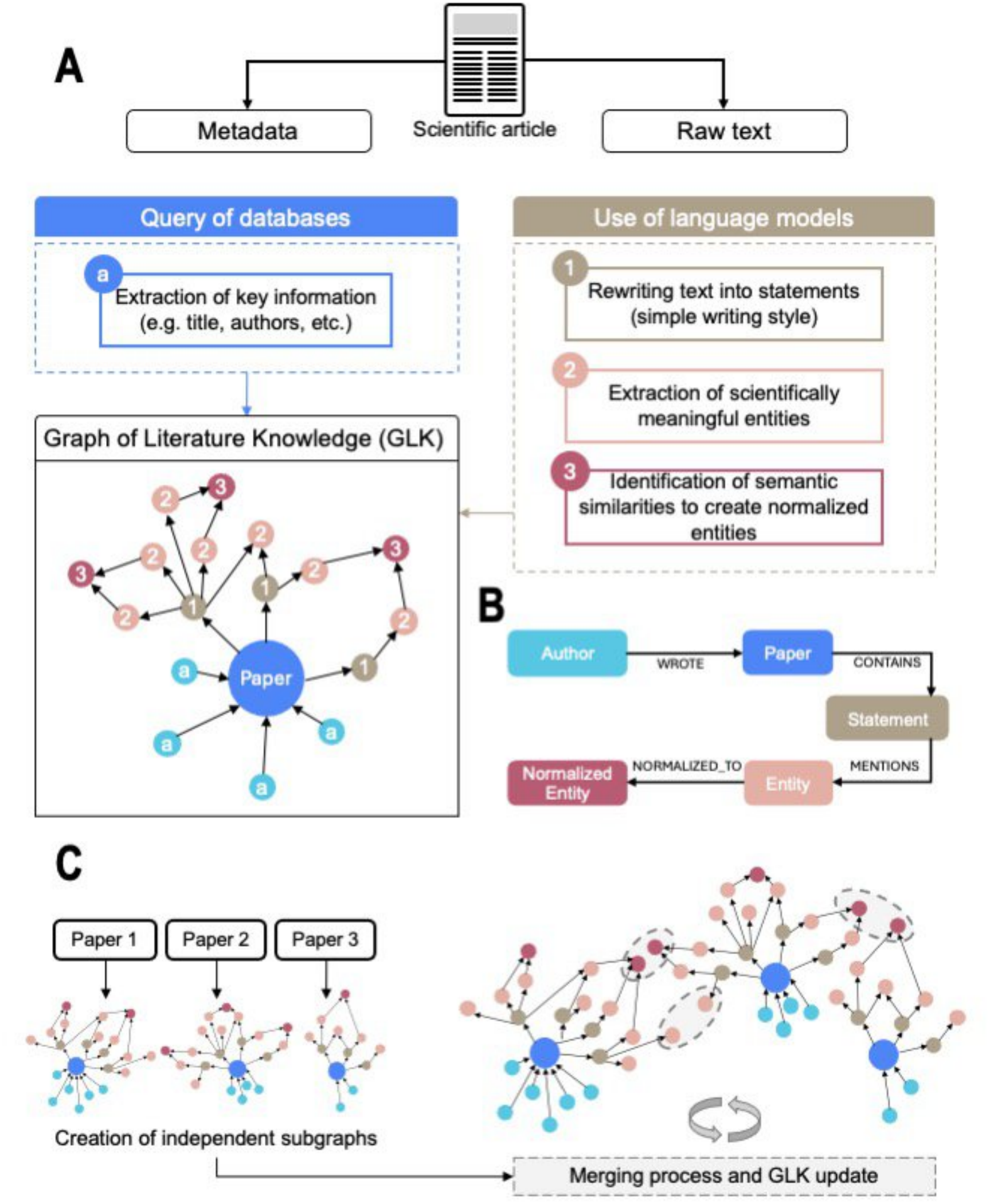
Schematic representation of the automated processing procedure developed to convert a corpus of scientific articles into a Graph of Literature Knowledge (GLK). **(A)** The information content of a scientific article is processed by separating the metadata (shown in blue on the left) from the raw text (shown in brown on the right). Metadata are obtained by querying bibliographic databases to extract descriptive information, such as the title and list of authors. The raw text is processed by an LLM using a three-step procedure: (1) the original text is rewritten into simple, precise declarative sentences ("statements"); (2) specific terms of scientific interest ("entities") are extracted from these statements; and (3) the entities are compared in a LLM latent space and linked if their semantic similarity exceeds a given threshold. Information extracted from both metadata and raw text is then integrated into a Graph of Literature Knowledge (bottom), following the graph schema shown in **(B). (C)** The procedure described in (A) is performed for each paper independently. The resulting graphs are then searched for common entities. Positive matches, indicated by the grey dotted circles, are merged, thereby updating the final global Graph of Literature Knowledge.

##### 1. File format for the input articles

XML formats of the articles are used, and specifically, JATS XML, when available. To launch the workflow, users can either provide a list of DOIs (the associated XML files are then retrieved automatically when they are available), or XML files grouped together in a single directory.

##### 2. Metadata retrieval

Article metadata can be retrieved in two ways. If the input data is a list of DOIs, article metadata are retrieved automatically from Europe PMC using its RESTful API^2^, queried by DOI. If the input data is a folder containing articles in XML format, then the article metadata are parsed from the “article-meta” section using the Python lxml library^3^ (v.3.1.1). Finally, metadata such as the article title, the list of authors, the journal, the year of publication, and the PMCID are stored in the GLK workflow.

##### 3. Raw text retrieval

By default, raw text corresponds to the abstract section of the article. If the input data is a list of DOIs, the abstract is retrieved from Europe PMC using its RESTful API queried by DOI. If the abstract is not available, the full text in XML format is downloaded using the Europe PMC RESTful API^4^, queried by PMCID retrieved during the metadata retrieval step. The XML file can then be parsed to retrieve the text from the “abstract” section of the “article-meta” section.

##### 4. Prompting strategies independant of the choice of the language model

The workflow is based on a strategy of unrestricted extraction from LLMs. In other words, the goal is to maximize the LLM’s ability to synthesize and identify important information in unstructured data (raw text). To do this, a first prompt enables the extraction of “statements” that are concise and clear reformulations of scientific ideas found in raw text. A second prompt extracts important words – called “entities” – from the statements.

These prompts are managed by the Python framework DSPy (v.3.2.1) (17), which enables programming an LLM rather than directly prompting it (see **Supplementary Data File S1)**. The requested task, as well as the types of input and output data, are thus specified in a DSPy abstraction that is responsible for constructing the final prompt. This eliminates the prompt’s dependence on the model being used and allows the workflow to be run with any preferred model.

The default language model used in the workflow is Gemma3:27b^5^. This model has the advantage of being small enough to be used on local, lab-scale servers, and provides satisfactory results in a reasonable amount of time (less than two hours). Nevertheless, it is possible to use any model by relying on the DSPy implementation.

##### 5. Nodes and relationships merging, entity normalization

Once the subgraphs corresponding to each paper have been generated, they are integrated in an overall graph by merging the nodes of the same type (“Author”, “Statement” and “Entity”) whenever they have identical values. The same merging principle is applied to relationships involving identical source-target pairs. Finally, an embedding model (pritamdeka/PubMedBERT-mnli-snli-scinli-scitail-mednli-stsb) generates embeddings of the graph entities after merging process. Semantic similarities are then identified by calculating the cosine similarity between all pairs of embeddings and retaining only those with a value greater than 0.80 (default value).

Similarity groups are constructed from pairs of entities with a cosine similarity of 0.90 (default value) or higher, using a Union-Find structure (18), *i.e.* a data structure designed to quickly and easily determine whether two elements belong to the same set and to merge multiple sets if necessary. This structure is particularly useful for identifying cycles in graphs (19). This structure is useful in the similarity searches because an entity is directly added to a group whenever it has a similarity of 0.90 or higher with at least one entity in that group. For each obtained similarity group, the entity that appears first in lexicographical order is then selected as the normalization key and finally converted to lowercase to become the shared normalized entity for all entities in the group.

##### 6. Graph storage and visualisation

The final graph, obtained with the GLK workflow is stored in Neo4j Community Edition (v.2025.08.0) using the Neo4j connector integrated into CocoIndex. CocoIndex connects to the Noe4j database to store the extracted nodes and relationships. A local Docker environment is used to deploy and run the Neo4j database and its associated interface, Neo4j browser^6^, for graph exploration and visualization.

## Availability

The GLK workflow is available on GitLab at https://gitlab.com/AnakimG/glk-workflow and archived on Zenodo^7^, where full source code and documentation are provided. An associated docker image enables users to reproduce the workflow using either the data described in this article or their own datasets.

## Literature review on the fungus *Podospora anserina*

### Corpus of texts

#### 1. Article selection

The corpus comprised 70 articles on *P. anserina* selected based on their availability as as open-access publications in Europe PMC (see **Supplementary Data File S2**).

#### 2. Article classification

The functional categories used to organize the articles in the corpus were initially defined using the online tool Consensus^8^. All the articles were then manually classified into these categories with the help of Gemini 3.1 Pro^9^, which was provided with the paper abstracts as input information. Each suggestion was carefully checked, and adjustments were made manually when necessary. In particular, categories that were initially disjoint were merged and renamed, so that articles would be finally classified in only one category. Descriptions of the categories can be found in **Supplementary Data File S3**.

### Graph of Literature Knowledge (GLK)

The final *P. anserina* graph of literature knowledge was obtained using the GLK workflow with its default parameters. A custom Python script (see **Supplementary Data File S4**) implementing neo4j-viz (v.1.8.0) and streamlit (v.1.60.0) enabled the visualization of the entire *P. anserina* graph by coloring the “Paper” nodes according to their scientific category.

### 1. Calculation of node degrees

Node degrees were calculated using the Neo4j Graph Data Science (GDS, v.2.21.0) ‘**`degree.stream`**’ procedure (see **Supplementary Data File S5**). For Author, Paper, and Statement nodes, the degree corresponded to the number of outgoing relationships, representing the number of papers authored, statements contained in a paper, and entities linked to a statement respectively. For Normalized Entity nodes, the degree corresponded to the number of incoming relationships from Entity nodes, representing the number of entities associated with each normalized entity.

The results were downloaded in JSON format *via* the Neo4j browser and converted into a histogram using a custom Python script.

### 2. Community analysis

To perform a community analysis, an projection of the *P. anserina* graph was constructed using the Neo4j GDS (v.2.21.0) **`graph.project`** procedure (see **Supplementary Data File S5**). This projection represents a simplified network containing only “Papers” nodes. These nodes are connected to another only if they mention at least one common normalized entity.

The projection was applied from the *P. anserina* graph as follows. First, the nodes of the projection were defined as the “Papers” nodes in the *P. anserina* graph. Next, the relationships were created by starting with the “NormalizedEnitiy” nodes and connecting them back to the “Papers” that mention them. Only those “NormalizedEntity” nodes occurring in 2 to 50 “Papers” were retained to reduce noise. Among all possible pairs of “Papers” sharing at least one “NormalizedEntity”, the weight property of their relationship was calculated as the actual number of shared “NormalizedEntity”. Finally, we ensure that there were no duplicate pair in order to construct an undirected network with a single edge per pair.

A community analysis was performed on this projected graph by calculating the Newman-Girvan modularity (20, 21) where the categories into which the articles were classified (see the “Article Classification” section) were considered as the communities of the graph. The following formula was used:

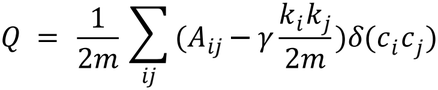

Where *Q* is the weighted Newman-Girvan modularity of the network, *m* is the sum of all edge weights, *A* is the adjency matrix of the graph, *k_i_* is the weighted degree of *i*, *γ* is the resolution parameter and *δ*(*c_i_ c_j_*) is 1 if *i* and *j* are in the same community else 0. It can be simplified to^10^:

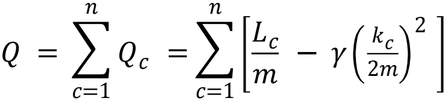

where the sum iterates over all communities *c*, *Q_c_* is the contribution of the community *c* to *Q*, *m* is the number of edges, *L_c_* is sum of weighted intra-community links for community *c*, *k_c_* is the sum of degrees of the nodes in community *c*, and *γ* is the resolution parameter.

We implemented this formula using the Neo4j GDS

**`graph.relationshipProperty.stream`** procedure (see **Supplementary Data File S5**). This allowed us to calculate, first, the observed proportion: 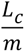; second, the expected proportion: 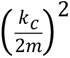; and finally, the overall modularity as well as the contribution of each scientific category to it. We choose to simply use the resolution parameter *γ* equal to 1.

A custom Python script (see **Supplementary Data File S6**) implementing neo4j-viz (v.1.8.0) and streamlit (v.1.60.0) enabled the visualization of the projected graph by coloring the “Paper” nodes according to their scientific category (see below).

### 3. LLM subgraph-based narrative generation

All the subgraph-based narratives were generated using a small model (Qwen3.5-9b^11^) and the DSPy framework (v. 3.2.1).

For each category, short descriptions of their scientific content were generated by following these steps: for each paper in the category, an initial prompt summarizes and extracts the key information from the abstract; all abstracts are then grouped into a single list, which is fed to a second prompt along with the category name. This prompt instructs the model to generate a concise description of the category by synthesizing the main topics described in the short abstracts of the articles (see **Supplementary Data File S1**).

In the case of graph-based narrative related to a normalized entity, a single prompt takes as input the normalized entity and the list of statements associated with it, and requests the LLM to return a summary containing all the information contained in the statements (see **Supplementary Data File S1**).

### Availability

The graph built for *P. anserina* using the GLK workflow is available in two formats in Zenodo^12^. The first is a .dump file that allows direct restoration of the graph database, and the second is a .cypher file that enables the graph to be reconstructed using Cypher queries contained in the graph.

A GitLab repository is available at https://gitlab.com/AnakimG/podospora-anserina-graph-of-literature-knowledge and archived on Zenodo^13^; it includes documentation on how to use the .dump and .cypher files with the Neo4j Docker Official Image^14^ (2025.08-community-ubi9) to visualize the *P. anserina* graph in the Neo4j Browser (v.neo4j-browser-2026.12.03+0).

### Podospora anserina GLK explorer

#### Technical details

An exploration application was developed in Python (v.3.13.5), using Streamlit (v.1.64.0), the Python libraries neo4j (v.6.3.1) to query the *P. anserina* graph, and neo4j-viz (v.1.10.0) to visualize it.

The source code is available at https://gitlab.com/AnakimG/podospora-glk-explorer and archived on Zenodo^15^. A Docker image that allows the application to be run locally is also shared there.

#### Examples of usage

The application was designed to perform the two types of exploration described in the Results section: bottom-up and top-down. It allows users to navigate the graph from papers to normalized entities—without ever having to write Cypher queries. Graph-based narratives can be generated by LLMs (a small one, with about 10 billion parameters is sufficient) if the user is able to provide an OpenAI-compatible API key.The generation of these narratives relies on the DSPy framework (v.3.4.0). Comprehensive documentation is provided within the application.

## Results

### From scientific articles to graphs of literature knowledge: the GLK Workflow

In this work, our objective is to exploit the vast amount of unstructured information contained in the texts of scientific publications. To this end, we created the bioinformatics "GLK" workflow (for Graph of Literature Knowledge), shown in **Figure 1**. From a selected bibliographic reference, the GLK workflow performs two extractions in parallel (**Figure 1A**). The first part is to retrieve the "metadata" associated with the publication (*e.g.* the title, the list of authors, etc.). This information will be used to describe the bibliographic reference explicitly in the graph of literature knowledge by applying the "Author > WROTE > Paper" scheme shown in **Figure 1B**. The second part involves using the raw text of the publication. Since the information is unstructured in this case, it is more difficult to predict in advance the type of data we will encounter (such as gene names, species, analysis methods, etc.). We therefore decided to use language models to perform extractions without any prior assumptions. The procedure consists of three steps. First, a specific part of the raw text is selected (for instance the section “abstract”). It is asked to be rewritten by the model to highlight "statements", *i.e.* simple, direct declarative sentences expressing a scientific idea. These sentences are used for a second extraction performed by the language model. This time, the goal is to identify important words (referred to as "entities") that are emblematic of the scientific knowledge contained in the original publications. Statements and entities will remain associated within the GLK by applying the "Paper > CONTAINS > Statement > MENTIONS > Entity" relationships from the graph schema presented in **Figure 1B**. The final step is to standardize the formulations used as entities (for example “fungus” and “fungi”), in order to identify all semantic links between different publications. For that, we use an embedding model latent space (see the **Materials and Methods** section). In the end, the obtained normalized entities remain linked to the original entities in the graph, *via* the "Entity > NORMALIZED_TO > NormalizedEntity" relationship of the data schema (**Figure 1B**). In the context of analyzing several articles, the procedure explained in **Figure 1A** is repeated independently for each article, allowing the generation of one graph per article (**Figure 1C**). Common normalized entities between graphs are finally merged, based on “exact-match” comparison (see the **Materials and Methods** section).

Thus, the GLK workflow is designed around two core principles. It ensures the independent analysis of each text, meaning that adding new sources does not require the reprocessing of documents that have already been analyzed. Also, it enables the “free extraction” of both statements and entities from text paragraphs, without being constrained by predefined ontologies or expert preconceptions regarding important scientific knowledge. This strategy aims to maximize the discovery of unexpected information that may later prove relevant within the final literature knowledge graph.

### Implementation of the GLK workflow in the context of a literature review on the fungus *Podospora anserina*

The fungus *P. anserina* is the model organism studied in our research laboratory. To test the relevance of the GLK workflow, we created a corpus made of 70 papers in which this species was used for biological research (see **Materials and Methods** section). Each of the articles was thus analysed independently, following the procedure presented in **Figure 1A** and using the abstract section as raw text for the use of the language model. As a result, we obtained a set of 70 subgraphs, which were then combined into a single, final GLK, which is shown in **Figure 2**. Nodes corresponding to “Paper”, “Author”, “Statement”, “Entity” and “Normalized Entity” are represented with different colors, following the graph schema explained in **Figure 1B**. Notably, more than 1,200 statements were automatically formulated (**Figure 2B**). They correspond to straightforward scientific ideas, such as:

**Figure 2:**
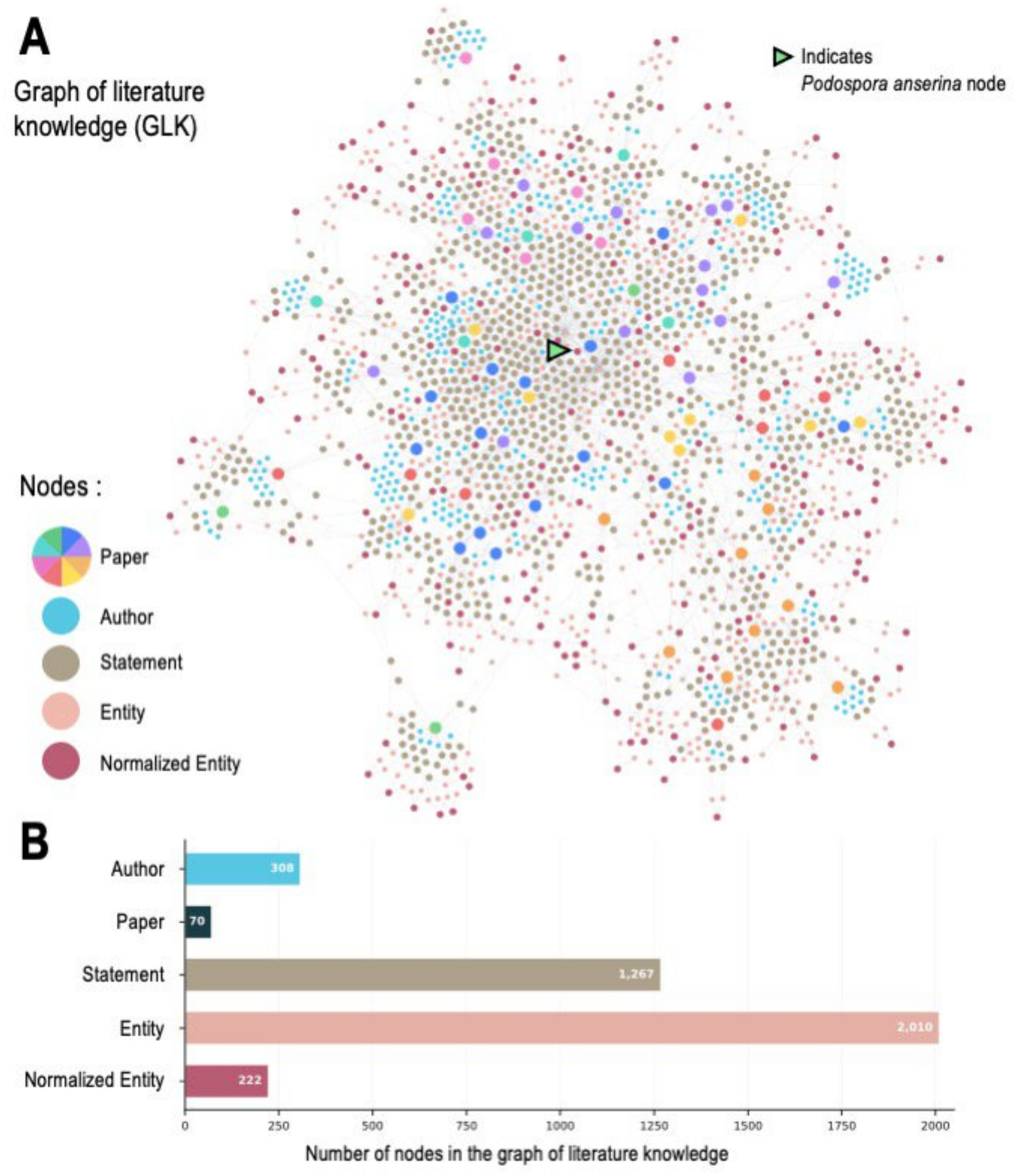
Graph of literature knowledge obtained in the context of a literature review on the fungus *Podospora anserina*. **(A)** Image of the graph obtained after application of the GLK workflow, from 70 articles related to research conducted with the model fungus *P. anserina*. Big nodes represent the papers. They are shown with different colours, corresponding to the scientific category, in which the articles belong. Small nodes in blue represent the authors, small nodes in grey represent the statements, small nodes in pink represent the entities, and small nodes in red represent the normalized entities. A green triangle indicates the position of the normalized entity *P. anserina* within the graph of literature knowledge. **(B)** Distribution of nodes in the graph presented in (A). The number of nodes per type is shown in a horizontal bar chart (values are displayed at the end of each bar). The graph comprises 308 author nodes, 70 paper nodes, 1,267 statement nodes, 2,010 entity nodes and 222 normalized entity nodes.

– “*P. anserina* colonizes herbivorous dung as a late colonizer” (22),

– “*P. anserina* contains genes potentially involved in lignin degradation” (23),

– “*P. anserina* has mat+ and mat− mating types determined by dissimilar allelic sequences” (24).

From these statements, more than 2,000 entities were extracted and were associated as 222 final normalized entities (**Figure 2B**). The normalization procedure thus allows for a drastic reduction in the number of terms (10-fold decrease), highlighting a certain redundancy among the entities initially extracted. Altogether, entities and normalized entities represent sets of words whose meanings are linked to knowledge accumulated in *P. anserina*, *e.g.* “filamentous fungi”, “fruiting body”, or “ascospore” (see below). Interestingly, the more centrally positioned an entity is within the graph, the more general it is, and the more connections it has to numerous publications. The emblematic example is that of the normalized entity ”Podospora anserina”, which, being extracted from all publications, is found in the middle of the graph (**Figure 2**).

To go further in our observations, we calculated for each node of the graph, the value of its degree, *i.e.* the number of edges that are incident to it. The results are presented in **Figure 3A**. We observed that the degree distribution is most variable for the Paper nodes; some provide only 5 or 10 statements, while others provide more than 20. It is worth noting here that the number of statements to be extracted is not a fixed parameter in the GLK workflow. It is adjusted automatically by the LLM, based on the raw text provided to it (in this case, the article abstracts). As for statement nodes, however, the observed degrees appear much more homogeneous, with an order of magnitude of only two or three extracted entities. This observation highlights the value of rewriting texts in the form of statements before proceeding with entity extraction. This effectively restricts the possible choices for the LLM, ignoring unnecessary stylistic terms and refocusing the attention of the LLM on exclusively scientific ones. Finally, we observed similar degree distributions for both author and normalized entity nodes (with an order of magnitude ranging from one to five). What is interesting here is that these nodes are the ones that link the articles used to build the network. Their connectivity thus highlights the complimentarity of the associated articles within the graph (the information they provide individually is not totally redundant) while remaining linked to each other (no article is totally unrelated to the others).

**Figure 3:**
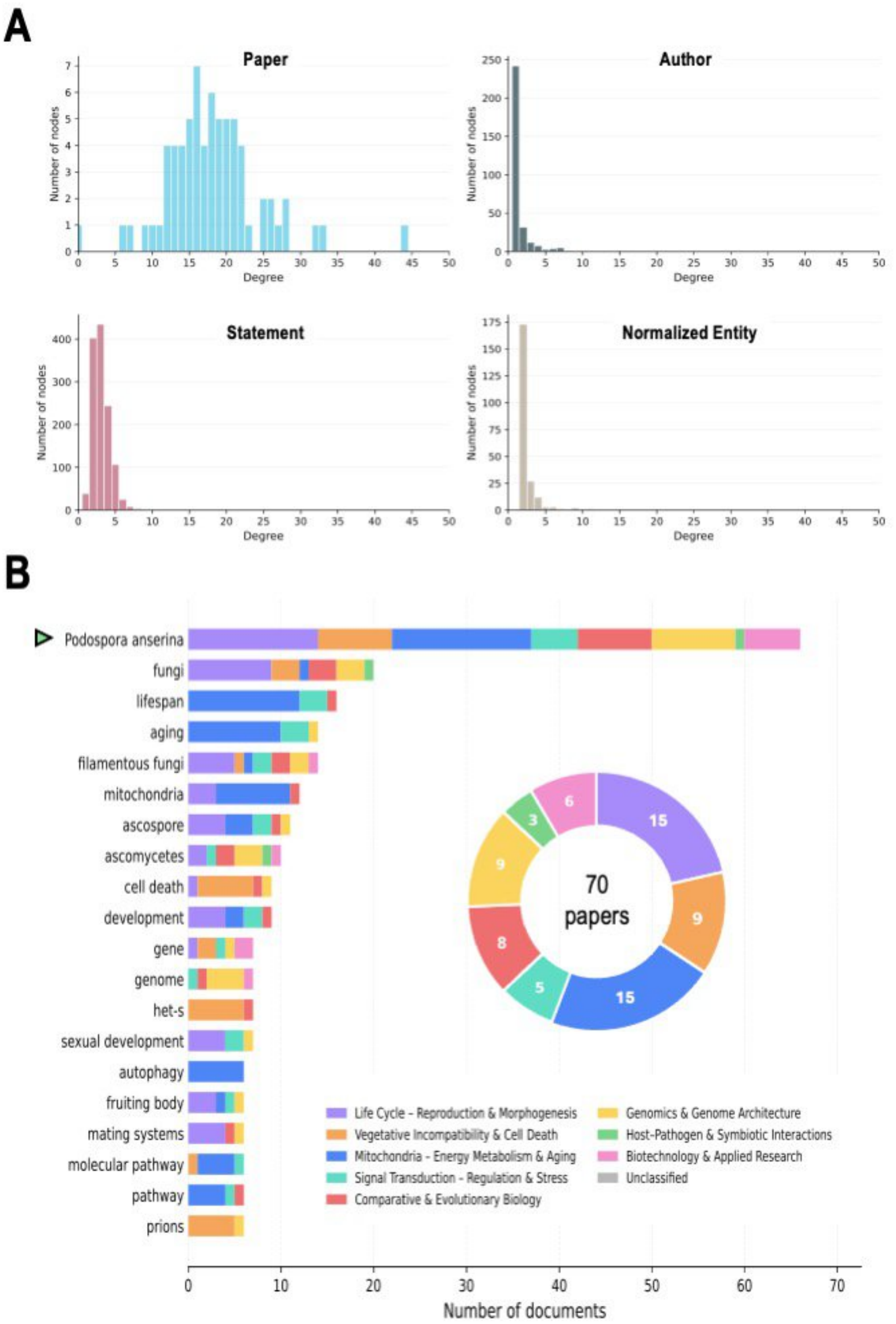
Degree distribution of the *Podospora anserina* graph of literature knowledge. **(A)** Each panel shows the number of nodes (y-axis) as a function of their degree (x-axis) for Paper (top left), Author (top right), Statement (bottom left), and Normalized Entity (bottom right) nodes. Here, the Author degree represents the number of different articles written by an author, the Paper degree represents the number of Statement nodes extracted from the abstract of a Paper, the Statement degree represents the number of Entity nodes extracted from a Statement, and the Normalized Entity degree represents the number of Entity variants linked to a Normalized Entity. **(B)** Presentation of the 20 Normalized Entity nodes most frequently linked to Paper nodes through the following path (see Figure 1B): Paper –[CONTAINS]→ Statement –[MENTIONS]→ Entity –[NORMALIZED_TO]→ Normalized Entity. For each Normalized Entity, the proportions of linked Paper nodes belonging to each category (see below) are represented by the corresponding colors in the bar. Distribution of the scientific publications represented by Paper nodes in the graph across the eight categories named: “Life Cycle – Reproduction and Morphogenesis”, “Vegetative Incompatibility and Cell Death”, “Mitochondria – Energy Metabolism and Aging”, “Signal Transduction – Regulation and Stress Response”, “Comparative and Evolutionary Biology”, “Genomics and Genome Architecture”, “Host–Pathogen and Symbiotic Interactions”, and “Biotechnology and Applied Research”. Numbers indicate the number of articles in each category.

### Evaluation of the biological relevance of the *Podospora anserina* GLK

The 70 scientific articles used to construct the first GLK in *P. anserina* are from a pre-existing corpus of texts compiled and maintained within our laboratory (see **Materials and Methods** section). These publications span the period from 2007 to 2025 and thus represent twenty years of research in the fungus *P. anserina*. Before being used to create a *P. anserina* GLK, they were classified into eight distinct categories, based on their primary thematic research focus (see **Materials and Methods**). The result is shown **Figure 3B**. The most prominent areas of study are “Mitochondria - Energy Metabolism and Aging” (15 articles) and “Life Cycle - Reproduction and Morphogenesis” (15 articles). *P. anserina* is indeed a key model for studying cellular aging, specifically focusing on the functional role of mitochondria in determining longevity. It also serves as a central system for understanding fungal growth and reproduction through its particularly original strategies of sexual development. Beyond these core topics, *P. anserina* remains also a powerful model for studies related to “Genomics and Genome Architecture” (9 articles) and “Vegetative Incompatibility and Cell Death” (9 articles), where it helps decipher mechanisms of genome evolution and self/non-self recognition, respectively. The remaining categories, *i.e.* “Comparative and Evolutionary Biology” (8 articles), “Biotechnology and Applied Research” (6 articles), “Signal Transduction - Regulation and Stress Response” (5 articles), and “Host–Pathogen and Symbiotic Interactions” (3 articles), further reveal the *P. anserina* utility in exploring fundamental principles of fungal biology and ecology.

In order to evaluate the biological relevance of the knowledge graph of literature for *P. anserina*, we extracted a list of the twenty most connected normalized entities. This is presented in **Figure 3B**. It is interesting to note that some of them, such as "Podospora anserina", "fungi", "filamentous fungi", "ascomycetes" or "gene", come from articles related to the eight topics of study of the fungus, while other terms, such as "lifespan/aging" or "cell death/het-S", come from thematically homogeneous articles (respectively, "Mitochondria – Energy Metabolism and Aging" and "Vegetative Incompatibility and Cell Death"). This highlights the ability of the GLK workflow to extract information that is both transversal and frequently cited in texts, but also information specific to certain types of publications related to more expert research questions on the fungus.

To reinforce these observations, we next performed an analysis of the graph organization into community structure (**Figure 4**). Our objective was to assess the extent to which articles belonging to the same research theme (in this case, the eight categories) were more strongly interconnected *via* the extracted entities than articles associated with arbitrary themes. In other words, we tried to determine whether the papers within their categories form distinct communities in the graph. To do this, we first transformed the GLK into a simpler graph containing only paper nodes (**Figure 4A**). The 70 articles were thus connected by edges in which the weight was directly proportional to the number of shared common normalized entities obtained from the analysis of their texts (**Figure 4B**). From this "paper - paper" graph, we calculated the Newman modularity value (see **Materials and Methods** section). Ranging from -0.5 and 1, it measures the strength of division of a network into modules. As a result, here, we obtained a value of 0.2. Greater than 0, this value confirms that the graph is organized into communities, although this organization is not very strong.

**Figure 4:**
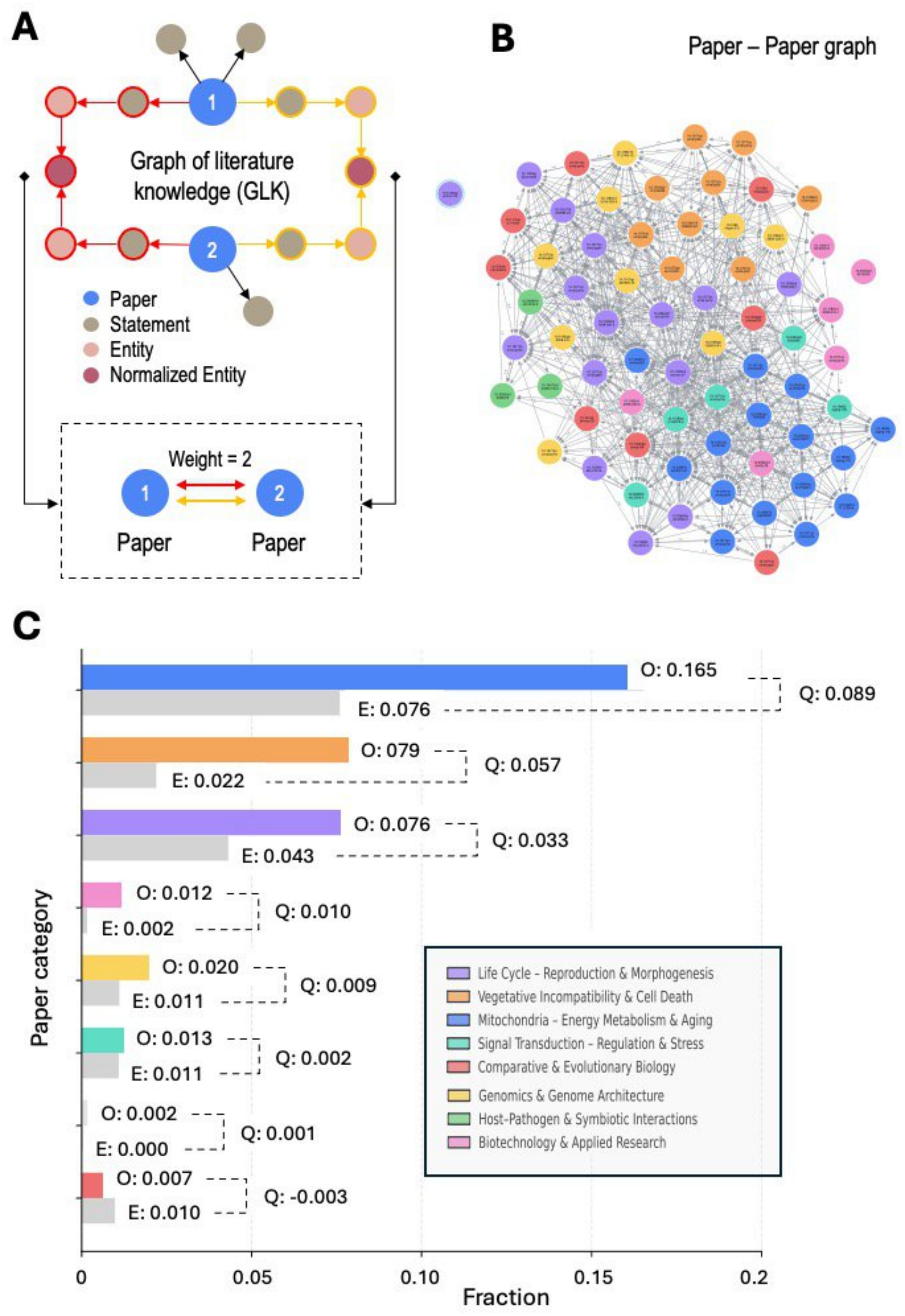
Analysis of the community structure observed in the *Podospora anserina* graph of literature knowledge. **(A)** Illustration of the process used to project the original graph of literature knowledge into a simplified version of the graph, in which nodes represent only papers. Such a “Paper – Paper” graph has the interest of reducing structural biases inherent to the definition of a GLK (see Figure 1), thus exclusively focusing on relationships between articles. Paper nodes are linked by an edge if they share at least one Normalized Entity node. Each edge is then associated to a weight value, which corresponds to the number of Normalized Entity nodes shared between the Paper nodes (weight equals 2 in this example, as Paper 1 and Paper 2 share two Normalized Entities *via* the red and the orange paths, respectively). **(B)** Visualization of the Paper – Paper graph obtained from the *P. anserina* graph of literature knowledge displayed Figure 2A. The Paper nodes are colored according to their category, as explained Figure 3B. **(C)** Barplots of the observed and expected fractions of edge weight within each category of articles, calculated under the Newman–Girvan null model (see **Materials and Methods**). (O) means the observed fraction of total edge weight within categories; (E) means the expected fraction under the null model; and (Q) means the Newman–Girvan modularity score, calculated as (Q = O - E).

To go a step further, we compared the observed proportion of weighted connections between Papers belonging to the same category and the expected proportion under a null model that preserves the weighted strength of the graph (**Figure 4C)**. The difference between the observed proportion and the expected one gives the category contribution to overall Newman’s modularity. We observed that the biological categories do not form completely distinct compartments. Indeed, three categories contribute most to the community structure. They are “Mitochondria - Energy Metabolism and Aging” (Q = 0.089), “Life Cycle - Reproduction and Morphogenesis” (Q = 0.057) and “Vegetative Incompatibility and Cell Death” (Q = 0.033). Notably these categories are also the most frequently represented in the *P. anserina* graph. Together, they cover more than half of the articles in the corpus (**Figure 3B)**. While this undoubtedly has an effect on the observed result, it is not the only factor. We thus observed that the category “Genomics and Genome Architecture” contributes with a Q = 0.009, which is five time less than the value (Q = 0.033) calculated for the category “Vegetative Incompatibility and Cell Death”, which has the same number of articles (nine papers, see **Figure 3B**). This difference could be partly explained by the transversal nature of the “Genomics and Genome Architecture” category, which may promote connections across categories. The concepts studied in this category are closely linked to high-throughput sequencing technologies and thus are relevant to several research fields. This is why they serve as bridges between papers in different categories. Conversely, a more specific category such as “Vegetative Incompatibility and Cell Death” concentrates its connections more within the category itself.

Thus, this analysis of the graph organization into communities allows us to confirm *i*) that the resulting topology of the *P. anserina* graph of literature knowledge is in general consistent with the way the articles in the corpus were grouped into broad research themes — which is reassuring, and *ii*) that the connections between analysed papers appeared to be stronger for some themes than for others. This latter observation reveals some relatively unexpected thematic overlaps between articles covering *a priori* diverse topics.

### Examples of using the graph of literature knowledge to strengthen expertise in fungal biology

In this final section, we present examples of how the graph, derived from the literature on *Podospora anserina*, can be used. The purpose of these examples, which are not exhaustive, is to provide concrete illustrations of the added value we see in organizing collections of texts into a GLK. They are presented in the form of two case studies, which are emblematic of two different usage strategies for utilizing the *P. anserina* knowledge network.

#### Use case #1: the top-down strategy

One of the categories used to classify the articles analyzed using the GLK workflow is called “Vegetative Incompatibility and Cell Death”. While this topic may be obvious to experts in the biology of *P. anserina*, it may be difficult for those who are just starting to work with this model organism. To better understand it, one traditional approach would be to search the public databases for relevant resources using keywords such as “vegetative incompatibility”, “cell death” and “Podospora anserina”. A more recent strategy would be to write a prompt to query a general-purpose LLM tool, such as ChatGPT, Gemini or Claude. Despite being very different from a computational point of view, the learning challenge would be, finally, the same in both situations. How to “digest” the collected information, *i.e.* verify its biological relevance, organize it, understand it ?

In this context, we believe that using the GLK is an interesting tool. Users can indeed easily extract articles belonging to this specific category (see **Figure 5A**) and then obtain lists of 1) all statements and 2) all normalized entities extracted from the texts’ abstracts. These entities can be ranked by the number of times they occur. The results are presented in **Table 1**. What is interesting is that key concepts, *i.e.* concepts that are particularly critical to understand are immediately highlighted, because they appear in several articles incorporated into the knowledge graph. In the example here, the term "het-s," "prion," and "amyloid" should be considered with attention. To better understand these entities, reading the associated statements can be very helpful (see **Supplementary Data File S3**), with the possibility of consulting (at any time) the original text of the articles.

**Figure 5:**
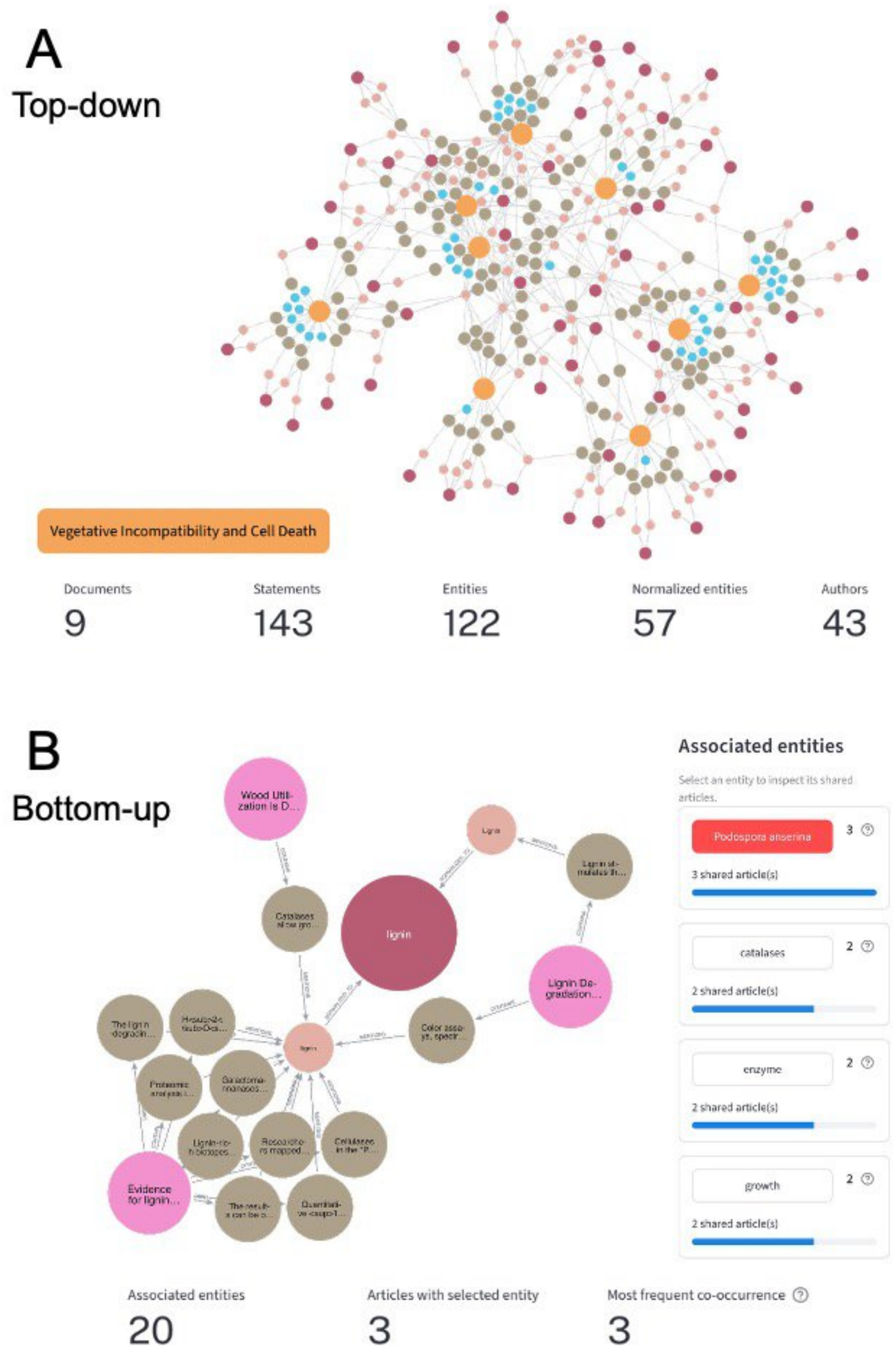
Screenshots showing how the GLK web tool can be used to explore the graph of literature knowledge in *Podospora anserina*. The exploration of the *P. anserina* graph can be done by following two strategies, respectively named "Top Down" **(A)** and "Bottom Up" **(B)**. The top-down strategy consists in selecting a subset of paper nodes, together with their associated statements and entities, based on a common property. Examples of all articles that belong to the “Vegetative Incompatibility and Cell Death” category are shown in (A). The "bottom-up" strategy consists of choosing a normalized entity of interest in the graph and exploring its immediate neighborhood. Associations are thus revealed, such as the link between the entities "lignin" and "catalases" shown in (B).

**Table 1:** List of the 10 normalized entities present in the literature knowledge subgraph consisting of articles from the "Vegetative Incompatibility and Cell Death" category. These terms represent the key concepts that are essential for understanding the biological phenomena of vegetative incompatibility and cell death in *Podospora anserina*. They are listed in order of importance to help users start learning effectively.

| **Normalized entity** | **Associated papers (DOI)** |
|---|---|
| Podospora anserina | 8 papers: 10.1038/s41559-022-01734-x ; 10.1073/pnas.2109418119 ; 10.1080/12298093.2024.2322211 ; 10.1371/journal.pbio.1001451 ; 10.1371/journal.pbio.1001459 ; 10.1371/journal.pbio.1002059 ; 10.1371/journal.pone.0034854 ; 10.1534/g3.113.006262 |
| cell death | 6 papers: 10.1073/pnas.2109418119 ; 10.1371/journal.pbio.1001451 ; 10.1371/journal.pbio.1001459 ; 10.1371/journal.pbio.1002059 ; 10.1371/journal.pone.0034854 ; 10.1534/g3.113.006262 |
| het-s | 6 papers: 10.1080/12298093.2024.2322211 ; 10.1371/journal.pbio.1001451 ; 10.1371/journal.pbio.1001459 ; 10.1371/journal.pbio.1002059 ; 10.1371/journal.pcbi.1007922 ; 10.1371/journal.pone.0034854 |
| het-s prion | 5 papers: 10.1080/12298093.2024.2322211 ; 10.1371/journal.pbio.1001451 ; 10.1371/journal.pbio.1001459 ; 10.1371/journal.pbio.1002059 ; 10.1371/journal.pone.0034854 |
| prions | 5 papers: 10.1080/12298093.2024.2322211 ; 10.1371/journal.pbio.1001451 ; 10.1371/journal.pbio.1001459 ; 10.1371/journal.pcbi.1007922 ; 10.1371/journal.pone.0034854 |
| amyloid | 4 papers: 10.1371/journal.pbio.1001451 ; 10.1371/journal.pbio.1001459 ; 10.1371/journal.pbio.1002059 ; 10.1371/journal.pone.0034854 |
| protein | 4 papers: 10.1038/s41559-022-01734-x ; 10.1371/journal.pbio.1001451 ; 10.1371/journal.pbio.1001459 ; 10.1371/journal.pbio.1002059 |
| het-s protein | 3 papers: 10.1371/journal.pbio.1001451 ; 10.1371/journal.pbio.1001459 ; 10.1371/journal.pbio.1002059 |
| helo domain | 3 papers: 10.1038/s41559-022-01734-x ; 10.1371/journal.pbio.1001451 ; 10.1534/g3.113.006262 |
| fungi | 3 papers: 10.1073/pnas.2109418119 ; 10.1371/journal.pbio.1002059 ; 10.1534/g3.113.006262 |

Thus, the graph of literature knowledge allows users to distinguish, without any preconceived ideas, between concepts that are particularly important to understand the biology of the fungus (these are the shared entities between many papers) and those that are only of secondary interest (the other entities, specific to few articles). In terms of learning, this is a powerful tool, as it allows for a step-by-step progression from the general to the more specific. It should be noted that what has been done here for one category of articles could also be done for any other subset of articles (for example, all articles written by the same person, or all articles published in a particular journal, etc.).

#### Use case #2 : the bottom-up strategy

In this second scenario, we propose using the GLK with the aim of strengthening one’s knowledge around a specific concept. To illustrate this, we decided to use the graph to learn more about the ability of *P. anserina* to degrade lignin. Indeed, lignin is one of the major components of plant biomass. It is what makes the wood rigid and strong. Lignin also plays a protective role, both physical and chemical, for complex carbohydrates such as cellulose and hemicelluloses, which have high energy value in the plant (25). In this context, the degradation of lignin, *i.e.* the “delignification”, represents a critical step in various biotechnological applications, such as the biological pretreatment of lignocellulosic waste for bioenergy and the sustainable valorization of aromatic polymers (26).

To achieve effective delignification, two main strategies are generally employed: conventional chemical pretreatments, which are energy-intensive, costly, and environmentally detrimental, and biological alternatives using ligninolytic fungi. Thus, we searched for the presence of an entity named “Lignin” in the graph of *P. anserina*. It was present and linked to 12 statements from three different scientific articles (see **Figure 5B**). These three articles belong to the category “Biotechnology and Applied Research”, which is relevant with the potential practical applications of this ongoing exploration. Interestingly, we found that associated entities are “*Podospora anserina*”, “catalases”, “enzymes” and “growth” (**Figure 5B**), which is supported with statements such as:

– “Catalases allow growth in the presence of lignin”,

– “Lignin stimulates the growth and fertility of *Podospora anserina* in liquid cultures”

– “Researchers mapped wheat straw lignin during fungal growth to evaluate P. anserina as a source of lignin-active enzymes”.

Taken together, this information, extracted from the graph with just a few mouse clicks, offers valuable clues regarding the potential use of *P. anserina* as a natural lignin-degrading organism. There is undoubtedly an interest in continuing these investigations through the detailed reading of the texts of the articles thus identified in the network.

Once again, the GLK enabled rapid exploration and efficient triage of the bibliographic research process, without any preconceived notions regarding a broad topic. This is one example among myriad of other possibilities; the same approach could, for instance, be applied using the terms "catalases" or “enzymes” to learn more about the role of these enzymes in delignification, and so on…

#### The icing on the cake: using a small LLM to narrate the selected subgraphs

Once a subset of nodes in the GLK has been selected, whether with the "top down" or "bottom up" strategy described above, the user has relevant information to organize their in-depth reading work. In this context, we tested the possibility of providing this information to an LLM, asking it to "narrate" it, *i.e.* to construct a coherent text based on the elements selected from the graph. The results obtained using the graphs from examples #1 and #2 are shown in **Table 2**. While this last step may give the impression of a step backwards (we are regenerating texts, whereas the graph was built from texts precisely), what should be stressed here is the possibility of using an LLM model much less bulky than those used in the GLK workflow (see **Materials and Methods** section). Also, information initially disjointed in different articles is brought together in a condensed summary that can easily be assimilated or shared and thus serve as an elegant conclusion to an exploration of the knowledge available in the literature and related to *P. anserina*.

**Table 2:**
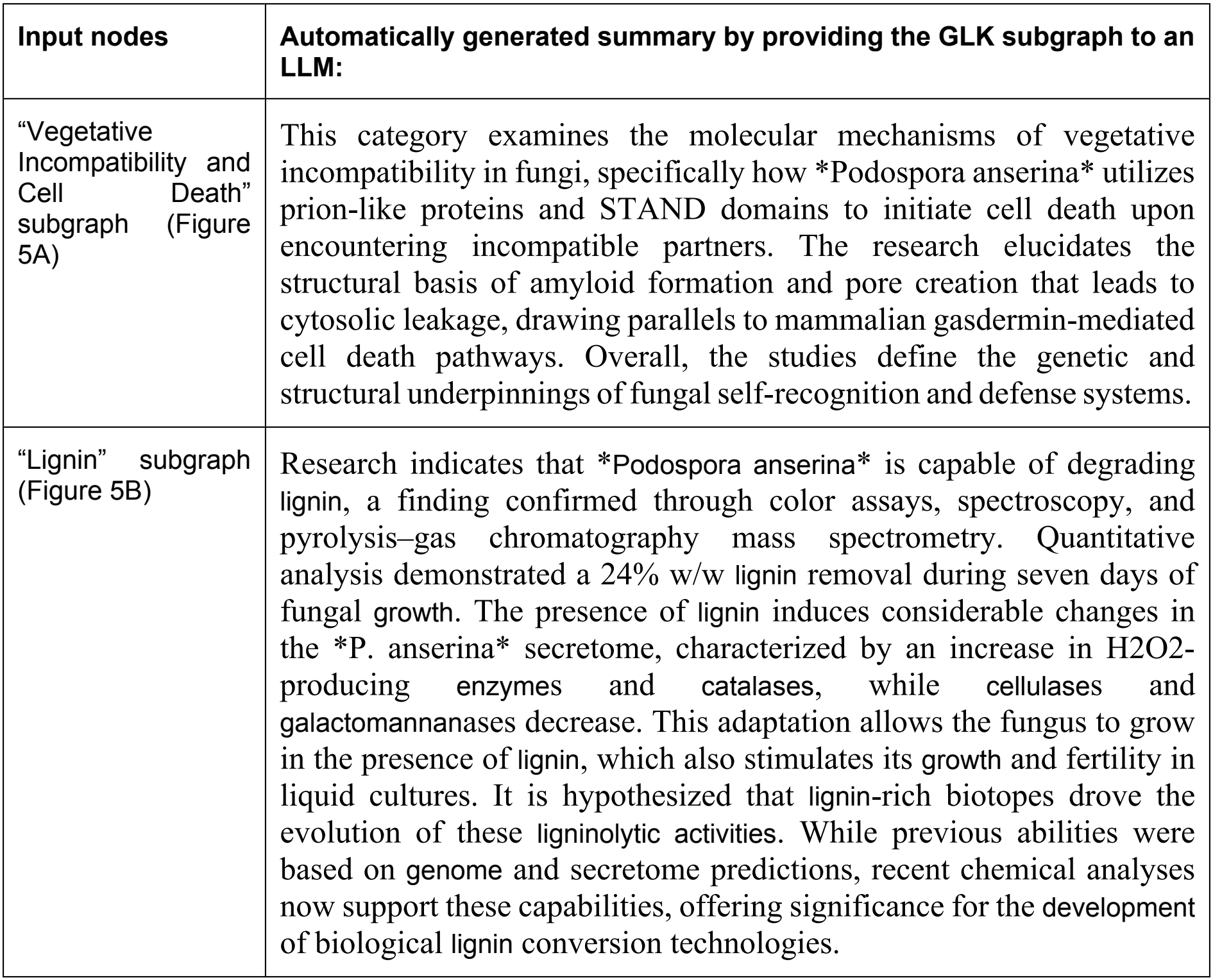
Examples of texts generated from a subset of nodes extracted from the *Podospora anserina* graph of literature knowledge. The words highlighted in grey correspond to entities that are also found in the graph. They can potentially be used to start a new exploration (“bottom-up” strategy).

| **Input nodes** | **Automatically generated summary by providing the GLK subgraph to an LLM:** |
|---|---|
| “Vegetative Incompatibility and Cell Death” subgraph (Figure 5A) | This category examines the molecular mechanisms of vegetative incompatibility in fungi, specifically how *Podospora anserina* utilizes prion-like proteins and STAND domains to initiate cell death upon encountering incompatible partners. The research elucidates the structural basis of amyloid formation and pore creation that leads to cytosolic leakage, drawing parallels to mammalian gasdermin-mediated cell death pathways. Overall, the studies define the genetic and structural underpinnings of fungal self-recognition and defense systems. |
| “Lignin” subgraph (Figure 5B) | Research indicates that *Podospora anserina* is capable of degrading lignin, a finding confirmed through color assays, spectroscopy, and pyrolysis–gas chromatography mass spectrometry. Quantitative analysis demonstrated a 24% w/w lignin removal during seven days of fungal growth. The presence of lignin induces considerable changes in the *P. anserina* secretome, characterized by an increase in H2O2-producing enzymes and catalases, while cellulases and galactomannanases decrease. This adaptation allows the fungus to grow in the presence of lignin, which also stimulates its growth and fertility in liquid cultures. It is hypothesized that lignin-rich biotopes drove the evolution of these ligninolytic activities. While previous abilities were based on genome and secretome predictions, recent chemical analyses now support these capabilities, offering significance for the development of biological lignin conversion technologies. |

## Discussion

In a context of ever-increasing knowledge accumulation, having methods to identify, sort and organise the most critical information related to a specific area of expertise is a valuable resource. In this work, we present an original strategy for the automated computational analysis of scientific articles. This strategy allows scientific facts and their associated key concepts to be extracted and organised into a graph structure, without making any prior assumptions about what is important, or what is not. The type of graph we propose, referred to as Graph of Literature Knowledge, differs from knowledge graphs in the strict sense, as it does not rely on predefined ontologies to structure information. Instead, it leverages the capabilities of language models to identify, compare, and condense scientific observations, dispersed across unstructured texts. This approach avoids the need to define *a priori* the concepts and the relationships to be extracted, thereby allowing scientific knowledge to be represented without imposing predefined classification schemes. Developed following Open Source Community standards, we share a bioinformatics workflow, named “GLK”, allowing anyone who wishes to apply the method described here to their own corpus of texts.

From an operational point of view, the GLK workflow has several advantages. First, the analysis of scientific articles is carried out independently for each article. It allows progressive addition of new papers over time. This is made possible by the innovative structure of the graph and the strategy of free entity extraction by LLMs. Information condensation occurs during the semantic similarity search, which is performed on all entities in the graph whenever a new article is added, thereby enabling effective linking of the knowledge contained in that article to previously extracted knowledge. Second, the extractions are carried out both in a constrained manner (for the descriptions of the bibliographic references) and in a free manner (part of the extraction of “statements” and “entities”). To do this, we use two very different methods. The first relies on the exploitation of article metadata, already very well organised in databases, while the second exploits the power of LLMs, owing to their ability to simplify texts and identify the parts that require the most attention from the reader. We believe we have developed a good compromise between the controlled rigidity of knowledge graphs and the uncontrolled flexibility of text analysis by language models. Third, we paid particular attention, in this context, to the issue of writing prompts to guide the use of LLMs. In particular, we wanted the results to remain as stable as possible, regardless of the part of the text analysed, the field of study, or the model used. To this end, we used the open-source framework DSPy. It allows for the programming of large language models (LLMs) rather than relying on manual prompting. In practical terms, it means that the LLM pipeline is described as structured Python code, and it is the DSPy framework that automatically compiles the program by generating the prompts, according to the desired task, and parses the output in the requested format. DSPy also enables the automatic optimization of instructions in a prompt for a new model. These optimized instructions can easily be integrated into the existing workflow without requiring changes to its underlying structure. This approach therefore reduces the dependency of the workflow on model-specific prompts, which is a significant advantage in a context of rapidly evolving LLM performance.

We applied the GLK workflow to a corpus of texts related to the fungus *P. anserina*. This is the model species used in our biology research laboratory. During the process, we quickly recognized the value of using article files in an XML format (rather than in PDF format, which is more widely used for the dissemination of research). Indeed, PDF files are primarily designed to preserve the visual layout of documents for visualization and printing. As a result, their textual content can contain layout-related elements that interfere with text parsing such as headers and footers, non-standard Unicode characters, line breaks, etc. These issues can lead to incorrectly ordered or fragmented text and can affect downstream information extraction. In contrast, XML provides a semantically structured representation of the document, in which textual content is organized according to the logical structure of the article, such as sections, paragraphs, titles, and references. In particular, the Journal Article Tag Suite (JATS) XML standard was specifically designed to represent the structure and metadata of scholarl articles. This structure allows the textual content to be extracted while preserving its original semantic organization. In the end, we obtained the first knowledge graph of the literature on *P. anserina*, based on the analysis of all abstract sections. Of course, it would be interesting to repeat the process from other parts, such as the results, materials and methods sections or even the discussion. This is what the GLK workflow makes it easy to do, according to each person’s interests.

Ultimately, what is important is that the graphs of literature knowledge obtained offer the advantage of enabling exploration either from the general to the specific ("top-down" strategy) or from the specific to the general ("bottom-up" strategy). Indeed, the hierarchical organization of extracted data, whether derived from bibliographic metadata or through the analysis of raw text, is highly useful for tracking, step by step, how pieces of knowledge are linked together. In this way, concepts presented in articles published at different times, or associated with unrelated studies, can be brought together. Also, a scientist exploring the graph can verify at any time, the relevance of their work and maintain a critical perspective on the data extracted automatically *via* the GLK workflow. This is a key element of the method, which is there to facilitate the work of bibliographic research, thus allowing the researcher to save valuable time which can be used for these exploration steps, with higher added value from a scientific point of view.

Finally, in a context where general-purpose LLMs are becoming increasingly high performance, it is important to recall the objectives of the creation of the GLK workflow and thus its rationale. We believe three aspects are of particular interest. First, because the workflow is open source and modular, the choice of the LLM model used during the extraction phase can be adapted to the resources available to the user, from a local small model, to a larger hosted one, without altering the logic of the process. This is not a trivial consideration, in a context where data sovereignty, cost, and infrastructure constraints are key challenges for research laboratories. Second, and perhaps more fundamentally, the graph, once constructed, becomes a self-sufficient data structure. Exploring it, querying it, or navigating its semantic neighborhoods no longer strictly requires an LLM. At most, a very small model may be invoked to “narrate” a subgraph in natural language for the reader’s convenience, but it is not mandatory. The intellectual work of structuring knowledge has already been done, and is stored in a transparent, inspectable, and reusable form. Third, and on a more reflective note, the interest of general-purpose artificial intelligence tools often lies in their speed and apparent power. But in that respect, one may ask what remains of the learning process itself, which relies on the repetition of reading (and re-reading), and of human deep thinking, which requires time on the human, not the machine scale. A tool that simply accelerates the consumption of raw texts does not necessarily accelerate the construction of a strong and valuable expertise.

The GLK workflow is, in this sense, a deliberate compromise: it automates the mechanical and repetitive aspects of literature synthesis while preserving a structured, navigable object that invites the reader to engage with the material at their own pace.

## Acknowledgements

The authors would like to thank Linda Sperling for careful reading of the manuscript and important comments.

## Data, scripts, code, and supplementary information availability

**Supplementary Data File S1. Zip archive.**

Documentation of the DSPy-based prompting strategy and examples of the prompts used throughout the GLK workflow.

**Supplementary Data File S2. Excel file.**

Initial and filtered bibliographic corpora of articles on *Podospora anserina*.

**Supplementary Data File S3. PDF file.**

Description of the categories used to classify the 70 articles used to create de *P. anserina* graph.

**Supplementary Data File S4. ZIP archive.**

Python script and associated documentation (README and requirements.txt) for visualizing the complete *Podospora anserina* graph in Neo4j, with Paper nodes color-coded according to their scientific categories.

**Supplementary Data File S5. ZIP archive.**

Cypher scripts and associated documentation for performing network analysis of the *Podospora anserina* graph including queries used to calculate graph statistics and node degree distributions, queries used to construct projected Paper-Paper graph from shared normalized entities, queries used to calculate observed and expected modularity and category-specific contributions on the Paper-Paper graph.

**Supplementary Data File S6. ZIP archive.**

Python script and associated documentation (README and requirements.txt) for visualizing the Paper-Paper graph of the *Podospora anserina* graph in Neo4j.

## Footnotes

1 https://pypi.org/project/cocoindex/1.0.16/

2 https://www.ebi.ac.uk/europepmc/webservices/rest/search

3 https://lxml.de

4 https://www.ebi.ac.uk/europepmc/webservices/rest/{pmcid}/fullTextXML

5 https://goo.gle/Gemma3Report ; https://huggingface.co/google/gemma-3-27b-it

6 https://hub.docker.com/_/neo4j

7 https://doi.org/10.5281/zenodo.25239305

8 https://consensus.app/

9 https://app.1min.ai/

10 https://networkx.org/documentation/stable/reference/algorithms/generated/networkx.algorithms.community.quality.modularity.html

11 https://huggingface.co/Qwen/Qwen3.5-9B

12 https://doi.org/10.5281/zenodo.25245577

13 https://zenodo.org/records/25245577

14 https://hub.docker.com/_/neo4j

15 https://zenodo.org/records/25245881

