## Supplementary Data S1 for "Graphs of Literature Knowledge produced with LLMs unlock decades of research on the filamentous fungus *Podospora anserina*"

### Supplementary File S1 – DSPy-based prompts

The prompts of the GLK workflow are managed by DSPy. Each processing step relies on its own prompt. Its structure relies on various abstractions. The first is the signature, it is used to specify the task the LLM has to perform, as well as the format of the input data and the expected output format (see glk-workflow/pipeline/signatures). The second type of abstraction is modules. They are used to specify how the task described in a signature should be performed (Predict, Chain of Thought, etc.—https://dspy.ai/current/api/modules/ ).

We decided to implement the signature for rewriting paper abstracts and the one for entity extraction from these rewritten abstracts using a Chain of Thought module (https://dspy.ai/current/api/modules/ChainOfThought/).

When declaring modules, it is possible to add additional instructions that supplement those described in the signatures’ docstrings. The ones we added are listed in Table 1 under the `[[ ## completed ## ]]` prompt section (Table S1.1, see glk-workflow/pipeline/extraction).

Finally, DSPy enables prompts to be optimized by changing instructions or by adding/selecting effective examples (https://dspy.ai/current/tutorials/optimize_ai_program/). Given our strategy of free extraction, we did not want to guide the LLM’s responses. Thus, we did not use this last abstraction.

| | |
| --- | --- |
| Rewritte abtract | System message:<br><br>Your input fields are:<br>1. `abstract` (str): Scientif abstract<br>Your output fields are:<br>1. `reasoning` (str):<br>2. `rewritten_abstract` (str): Scientific abstract rewritten as a sequence of explicit factual statements suitable for knowledge graph extraction.<br>All interactions will be structured in the following way, with the appropriate values filled in.<br><br>[[ ## abstract ## ]]<br>{abstract}<br><br>[[ ## reasoning ## ]]<br>{reasoning}<br><br>[[ ## rewritten_abstract ## ]]<br>{rewritten_abstract}<br><br>[[ ## completed ## ]]<br>In adhering to this structure, your objective is:<br>Rewrite a scientific abstract into a concise list of key factual statements to maximize<br>factual clarity and facilitate knowledge graph extraction.<br><br>Rewrite the abstract without changing its scientific meaning.<br><br>Rules: |

<table>
<tr>
<td></td>
<td>
* Preserve every factual statement from the original abstract.<br>
* Do not add, remove, or infer information.<br>
ach distinct factual statement or scientific idea as a separate bullet point.<br>
* Each bullet point must express exactly one main factual statement whenever possible.<br>
* Split complex, coordinated, or multi-clause statements into separate bullet points when they contain distinct facts or relationships.<br>
* Remove narrative expressions such as "we show", "we found", "this study demonstrates", or "the authors report".<br>
* Replace pronouns with explicit entity names.<br>
* Make relationships explicit when they are directly stated in the original text.<br>
* Preserve uncertainty and modality (e.g. "possible", "may", "likely", "suggests").<br>
* Preserve biological terminology, gene names, protein names, species names, and experimental observations.<br>
* Keep the wording concise and factual.<br>
* Do not merge unrelated facts into the same bullet point.<br>
present in the abstract.<br>
<br>
Output format:<br>
<br>
* One factual statement per bullet point.<br>
* Each bullet point must be a complete, self-contained sentence.<br>
* Produce only the bullet-point list.<br>
<br>
User message:<br>
<br>
[[ ## abstract ## ]]<br>
<h4>Background</h4>Publicly available RNA-seq datasets are often underused although being helpful to improve functional annotation of eukaryotic genomes. This is especially true for filamentous fungi genomes which structure differs from most well annotated yeast genomes. Podospora anserina is a filamentous fungal model, which genome has been sequenced and annotated in 2008. Still, the current annotation lacks information about cis-regulatory elements, including promoters, transcription starting sites and terminators, which are instrumental to integrate epigenomic features<br>
and physiological conditions, to complete the functional annotation of P. anserina genome. Out of the 10,800 previously annotated genes, 5'UTR and 3'UTR were defined for 7554, among which, 3328 showed differential transcriptional signal starts and/or transcriptional end sites. In addition, alternative splicing events were detected for 2350 genes, mostly due alternative 3'splice sites and 1732 novel transcriptionally active regions
</td>
</tr>
</table>

| | |
|---|---|
| | (nTARs) in unannotated regions were identified.<h4>Conclusions</h4>Our study provides a comprehensive genome-wide functional annotation of P. anserina genome, including chromatin features, cis-acting elements such as UTRs, alternative splicing events and transcription of non-coding regions. These new findings will likely improve our understanding of gene regulation strategies in compact genomes, such as those of filamentous fung<br>RNAs.<br><br>Respond with the corresponding output fields, starting with the field `[[ ## reasoning ## ]]`, then `[[ ## rewritten_abstract ## ]]`, and then ending with the marker for `[[ ## completed ## ]]`.<br><br><br>Response:<br><br>[[ ## reasoning ## ]]<br>The abstract describes a re-annotation effort of the *Podospora anserina* genome using 37 RNA-seq datasets. The original abstract contains several statements about the number of genes and features identified (e.g., genes with defined UTRs, genes with alternative splicing, novel transcriptionally active regions). These numbers should be preserved. The core task is to break down complex sentences into simpler, factual statements without adding any information not present in the original text. Narrative elements ("we took advantage", "our study provides") should be removed. Relationships between features and the organism should be explicitly stated.<br><br>[[ ## rewritten_abstract ## ]]<br>* Publicly available RNA-seq datasets are often underused for improving functional annotation of eukaryotic genomes.<br>* Filamentous fungi genomes differ in structure from well-annotated yeast genomes.<br>* *Podospora anserina* is a filamentous fungal model organism.<br> sequenced and annotated in 2008.<br>* The current annotation of *Podospora anserina* lacks information about cis-regulatory elements.<br>* Cis-regulatory elements include promoters, transcription starting sites, and terminators.<br>* 37 RNA-seq experiments were obtained under contrasted developmental and physiological conditions.<br>* These experiments were used to complete the functional annotation of the *Podospora anserina* genome.<br>* 10,800 genes were previously annotated in *Podospora anserina*.<br>* 5' UTRs and 3' UTRs were defined for 7554 of these genes.<br>* 3328 genes showed differential transcriptional signal starts and/or transcriptional end sites.<br>* Alternative splicing events were detected for 2350 |

| | |
| --- | --- |
| | genes.<br>* Most alternative splicing events involved alternative 3' splice sites.<br>* 1732 novel transcriptionally active regions (nTARs) were identified in unannotated regions.<br>* The study provides a genome-wide functional annotation of *Podospora anserina* genome, including chromatin features.<br>n includes cis-acting elements, such as UTRs, alternative splicing events, and transcription of non-coding regions.<br>* These findings will likely improve understanding of gene regulation strategies in compact genomes.<br>* Compact genomes are found in filamentous fungi.<br>* Characterization of alternative transcripts and nTARs paves the way for discovery of putative new genes.<br>* Characterization of alternative transcripts and nTARs paves the way for discovery of alternative peptides.<br>* Characterization of alternative transcripts and nTARs paves the way for discovery of regulatory non-coding RNAs.<br><br>[[ ## completed ## ]] |
| Entities extraction | System message:<br><br>Your input fields are:<br>1. `sentence` (str):<br>Your output fields are:<br>1. `reasoning` (str):<br>2. `entities` (list[str]):<br>All interactions will be structured in the following way, with the appropriate values filled in.<br><br>[[ ## sentence ## ]]<br>{sentence}<br><br>[[ ## reasoning ## ]]<br>{reasoning}<br><br>[[ ## entities ## ]]<br>{entities} # note: the value you produce must adhere to the JSON schema: {"type": "array", "items": {"type": "string"}}<br><br>[[ ## completed ## ]]<br>In adhering to this structure, your objective is:<br>Entity extraction rules<br>-----------------------<br>Extract scientific concepts that would make meaningful, reusable nodes in a biological knowledge graph.<br><br>Prefer concepts that are likely to appear in multiple publications and can be connected to other concepts. |

| | |
|---|---|
| | User message:<br><br>[[ ## sentence ## ]]<br>The study provides a genome-wide functional annotation of *Podospora anserina* genome, including chromatin features.<br><br>Respond with the corresponding output fields, starting with the field `[[ ## reasoning ## ]]`, then `[[ ## entities ## ]]` (must be formatted as a valid Python list[str]), and then ending with the marker for `[[ ## completed ## ]]`.<br><br><br>Response:<br><br>[[ ## reasoning ## ]]<br>The sentence discusses a genome-wide study of *Podospora anserina*, focusing on functional annotation and chromatin features. Key concepts for a biological knowledge graph include the organism itself, the genome, functional annotation, and chromatin. These are all likely to be referenced in other studies and are central to biological understanding. "Genome-wide" is a scope descriptor and doesn't represent a distinct entity.<br><br>[[ ## entities ## ]]<br>["Podospora anserina", "genome", "functional annotation", "chromatin"]<br><br>[[ ## completed ## ]] |

*Table S1.1 - Prompt and LLM response examples for rewritten abstract and entities extraction performed in the GLK workflow.*

We also used DSPy in our web interface, Podospora GLK Explorer, to generate graph-based narratives for exploration by scientific category (top-down) and for exploration of normalized entities (bottom-up). As with entity extraction in the GLK workflow, we used signatures and modules. The corresponding prompts are presented in Table 2.

To generate a summary of the categories in the graph, the abstracts of all papers in each category are summarized in a single sentence (see the first row “Category graph-based narrative : category article summarization” of Table 2), and these short sentences are then used to create the category summary (see the second row “Category graph-based narrative : scientific description of a category ” of Table 2). To generate the graph-based narrative for a normalized entity, all statements related to that entity are provided to the LLM (see third row “Normalized Entity graph-based narrative” in Table 2).

| | |
|---|---|
| Category graph-based narrative : category article summarization | System message:<br><br>Your input fields are:<br>1. `abstract` (str): The abstract to summarize.<br>Your output fields are:<br>1. `summarized_abstract` (str): The summarized abstract containing the main information from the original abstract. |

| | |
| --- | --- |
| | All interactions will be structured in the following way, with the appropriate values filled in.<br><br>[[ ## abstract ## ]]<br>{abstract}<br><br>[[ ## summarized_abstract ## ]]<br>{summarized_abstract}<br><br>[[ ## completed ## ]]<br>In adhering to this structure, your objective is:<br>Summarize to few phrases abstract of scientif articles.<br><br><br>User message:<br><br>[[ ## abstract ## ]]<br>In a screening for natural products with mosquito larvicidal activities, the endophytic fungus Podospora sp. isolated from the plant Laggera alata (Asteraceae) was conspicuous. Two xanthones, sterigmatocystin ( 1 ) and secosterigmatocystin ( 2 ), and an anthraquinone derivative ( 3) 13-hydroxyversicolorin B were isolated after fermentation on M 2 medium. These compounds were characterised using spectroscopic and X-ray analysis and examined against third instar larvae of Anopheles gambiae . The results demonstrated that compound 1 was the most potent one with LC 50 and LC 90 values of 13.3 and 73.5 ppm, respectively. Over 95% mortality was observed at a concentration 100 ppm after 24 h. These results compared farvourably with the commercial larvicide pylarvex® that showed 100% mortality at the same concentration. Compound 3 was less potent and had an LC 50 of 294.5 ppm and over 95% mortality was achieved at a concentration of 1,000 ppm. Secosterigmatocystin ( 2 ) revealed relatively weak activity and therefore LC values were not determined.<br><br>Respond with the corresponding output fields, starting with the field `[[ ## summarized_abstract ## ]]`, and then ending with the marker for `[[ ## completed ## ]]`.<br><br><br>Response:<br><br>[[ ## summarized_abstract ## ]]<br>Researchers isolated sterigmatocystin, secosterigmatocystin, and 13-hydroxyversicolorin B from an endophytic fungus of *Laggera alata*. Sterigmatocystin proved to be the most potent compound against *Anopheles gambiae* larvae, showing efficacy comparable to the commercial larvicide PyLarvex®.<br><br>[[ ## completed ## ]] |
| Category graph-based narrative : scientific description of a category | System message:<br><br>Your input fields are:<br>1. `category_name` (str): The name of the category to summarize.<br>2. `summarized_abstracts` (list[str]): A list of summarized abstracts from articles belonging to the category.<br>Your output fields are:<br>1. `reasoning` (str): |

```
2. `summarized_category` (str): A concise scientific description of the category, synthesizing the main topics and biological phenomena shared across the articles. Write 1–3 sentences in prose, not keywords or a list.
All interactions will be structured in the following way, with the appropriate values filled in.

[[ ## category_name ## ]]
{category_name}

[[ ## summarized_abstracts ## ]]
{summarized_abstracts}

[[ ## reasoning ## ]]
{reasoning}

[[ ## summarized_category ## ]]
{summarized_category}

[[ ## completed ## ]]
In adhering to this structure, your objective is:
        Write a short scientific description of a category of articles based on their summarized abstracts.
        The description should explain the main research topic, biological processes, mechanisms, or phenomena
        covered by the category. Write a coherent short paragraph, not a list of keywords.


User message:

[[ ## category_name ## ]]
3/4 - Mitochondria - Energy Metabolism and Aging

[[ ## summarized_abstracts ## ]]
["Dietary restriction extends lifespan in *Podospora anserina*, but mitochondrial plasmids negate this effect by integrating into the mitochondrial genome. These plasmids act as insertional mutators, primarily near rDNA loci, which explains their negative impact on lifespan extension under dietary restriction conditions.", "PaMTH1 is an O-methyltransferase in Podospora anserina protecting against oxidative stress. Deletion reduces stress resistance and lifespan, identifying it as a longevity assurance factor in lifespan control.", "Mitochondrial copper dynamics drive ageing in *Podospora anserina*, characterized by increased cytosolic copper and mitochondrial matrix leakage. Manipulating these levels extends lifespan, and similar copper-induced senescence markers appear in human fibroblasts, indicating a conserved molecular pathway across eukaryotes.", "The eukaryotic glyoxalase system detoxifies methylglyoxal in *Podospora anserina*. Co-overexpression of glyoxalase I and II extends lifespan on high glucose media, linking detoxification efficiency to cellular health and aging.", "In *Podospora anserina*, AOX-dependent respiration triggers mitochondrial biogenesis via a retrograde response to compensate for mitochondrial impairments. While oxygen consumption increases, ATP levels remain below wild-type, and ROS release is elevated, indicating a novel mechanism for cellular maintenance involving mitochondrial quality control.", "Deletion of the mitochondrial protease PaLon1 causes lethality at extreme temperatures and reduces lifespan
```

| | |
|---|---|
| | in filamentous fungi, highlighting its role in protein quality control and development. Furthermore, N-domain mutations disrupt proteolytic activity and the fungal life cycle, suggesting the N-domain's all-helical structure is essential for substrate interaction.", "Deletion of mitochondrial CLP protease in Podospora anserina unexpectedly increases lifespan and health. Human ClpP expression reverses this, confirming functional conservation. This validates the organism as a model for eukaryotic CLP protease studies.", "[ ## completed ## ]]", "In the fungal aging model *Podospora anserina*, autophagy levels increase during aging and nitrogen starvation. Deletion of the autophagy kinase *Paatg1* shortens lifespan, identifying autophagy as a key longevity assurance mechanism.", "Synergetic ablation of mitochondrial protease *PaCLPP* and AMPK subunit *PaSnf1* extends lifespan in *Podospora anserina*. This study highlights complex interactions between mitochondrial quality control and energy metabolism in aging control, with effects modulated by temperature and mating-type alleles.", "The i-AAA protease PaIAP regulates mitochondrial phospholipid homeostasis in the aging fungus *Podospora anserina*. Its absence extends lifespan by altering cardiolipin composition and inducing mitophagy, while PaIAP is required for stress adaptation.", "Research on Podospora anserina identifies mitochondrial pathways, mtDNA stability, and ROS balance as critical factors in aging. Cellular homeostasis relies on repair mechanisms and autophagy, though the complete signaling network remains partially understood.", "Ablation of the mitochondrial ATP-synthase assembly factor PaATPE triggers premature cell death via cyclophilin D-dependent mitophagy. Inhibiting autophagy or cyclophilin D restores lifespan, identifying autophagy-dependent cell death as a key response to impaired mitochondrial function in aging.", "This study demonstrates a tight connection between the MICOS complex, mitochondrial phospholipid homeostasis, and aging in *Podospora anserina*. It reveals that MICOS manipulation alters cardiolipin composition, promoting longevity through beneficial membrane properties and specific cardiolipin species.", "An oleic acid diet extends the lifespan of *P. anserina* and PaAtg24 deletion mutants by restoring autophagy and vacuole function via altered membrane trafficking. It additionally reduces reactive oxygen species production through a bypass of mitochondrial respiratory chain complexes I and II."]<br><br>Respond with the corresponding output fields, starting with the field `[[ ## reasoning ## ]]`, then `[[ ## summarized_category ## ]]`, and then ending with the marker for `[[ ## completed ## ]]`.<br><br><br>Response:<br><br>[[ ## reasoning ## ]]<br>The provided abstracts collectively investigate the molecular mechanisms governing aging and longevity in the filamentous fungus *Podospora anserina*, with a specific focus on mitochondrial function. Key themes emerge regarding the balance between energy production, oxidative stress, and cellular quality control; specifically, several studies highlight how mitochondrial proteases (such as PaLon1, PaCLPP, and i-AAA), the MICOS complex, and ATP synthase assembly factors regulate protein homeostasis and membrane integrity to extend lifespan. |

| | |
| --- | --- |
| | Additionally, the research explores the interplay between mitochondrial dynamics, including retrograde signaling and mitophagy, with metabolic interventions like dietary restriction or specific lipid diets that modulate ROS levels and autophagic flux to delay senescence. The consistent finding across these articles is that maintaining mitochondrial genomic stability, optimizing respiratory efficiency, and ensuring effective clearance of damaged components are critical for sustaining cellular health and extending organismal lifespan.<br><br>[[ ## summarized_category ## ]]<br>This category encompasses research into the regulatory networks linking mitochondrial bioenergetics, quality control, and aging in *Podospora anserina*. It details how specific mitochondrial proteins, including proteases, assembly factors, and structural complexes, govern cellular longevity by managing oxidative stress, preserving mtDNA integrity, and orchestrating autophagy-mediated clearance of damaged organelles. Furthermore, the works illustrate how metabolic adaptations, such as dietary modifications or the manipulation of respiratory pathways, influence these mitochondrial processes to delay senescence, highlighting conserved principles of eukaryotic aging where mitochondrial homeostasis serves as a central determinant of lifespan.<br><br>[[ ## completed ## ]] |
| Normalized Entity graph-based narrative | System message:<br><br>Your input fields are:<br>1. `normalized_entity` (str): The selected Normalized Entity.<br>2. `statements` (list[str]): The statements list linked to the Normalized Entity.<br>Your output fields are:<br>1. `reasoning` (str):<br>2. `summary` (str): The summary containing all the information from the statements.<br>All interactions will be structured in the following way, with the appropriate values filled in.<br><br>[[ ## normalized_entity ## ]]<br>{normalized_entity}<br><br>[[ ## statements ## ]]<br>{statements}<br><br>[[ ## reasoning ## ]]<br>{reasoning}<br><br>[[ ## summary ## ]]<br>{summary}<br><br>[[ ## completed ## ]]<br>In adhering to this structure, your objective is:<br>Summarize Statements linked to a specific Normalized Entity.<br><br><br>User message:<br><br>[[ ## normalized_entity ## ]]<br>het-s |

| | |
|---|---|
| | [[ ## statements ## ]]<br>["*het-s* is an allele that controls heterokaryon incompatibility in *Podospora anserina*.", "A consensus for the HET-s elementary triangular motif was devised by comparing HET-s homologs from different species.", "Comparative evolutionary analysis was performed on the N-terminal alpha-helical domain and the C-terminal prion-forming domain of HET-s.", "HET-S associates with and disrupts lipid membranes.", "HET-S displays features reminiscent of pore-forming toxins.", "HET-S induces toxicity after relocating to the cell membrane.", "HET-S oligomerizes in the membrane, leading to a loss of membrane integrity.", "HET-S relocates to the cell membrane after undergoing a trans-conformation.", "Het-s and Het-S C-terminal domain co-amyloidogenesis induces a conformational rearrangement in the N-terminal Het-S HeLo domain.", "Het-s mediates a conformational change in another protein to initiate programmed cytotoxicity.", "High-resolution structural data are available for HET-s.", "In vivo, the assembled form of the NWD2 N-terminal region activates the HET-S pore-forming protein.", "NWD2 can activate the HET-S pore-forming protein by converting the HET-S prion-forming region into the β-solenoid fold.", "NWD2 is encoded by the gene immediately adjacent to *het-S*.", "Prions propagate their conformation through a similar templating mechanism in both HET-s and mammalian PrP Sc.", "SCPS was used to investigate the replication of the prion forming domain of HET-s, a physiological fungal prion.", "Solid-state NMR analyses showed that HET-s induces the prion-forming domain of HET-S to adopt a β-solenoid fold.", "The amyloid fold adoption of HET-S may trigger toxicity.", "The cell death process associated with [Het-s] is associated with non-self recognition.", "The conformational change disrupts the globular HeLo domain of HET-S.", "The conversion of HET-S destabilizes membranes.", "The functions of the [Het-s] prion are related to meiotic drive.", "The gene *NWD2* is located immediately adjacent to the *het-s* gene.", "The liberated transmembrane segment targets HET-S to the membrane.", "The prion forming domain (PFD) of HET-s adopts a β-solenoid amyloid structure.", "The β-solenoid fold of NWD2 may template HET-S to adopt the amyloid fold.", "The β-solenoid fold was previously observed in HET-s.", "This disruptive activity of HET-S is enhanced when exposed to HET-s amyloids.", "When templated by [Het-s], HET-S undergoes a trans-conformation.", "[Het-s] induces cell death when interacting with HET-S, an allelic variant of HET-s."]<br><br>Respond with the corresponding output fields, starting with the field `[[ ## reasoning ## ]]`, then `[[ ## summary ## ]]`, and then ending with the marker for `[[ ## completed ## ]]`. |

*Table S1.2 - Prompt and LLM response examples for the scientific category summarization and the normalized entity graph-based narrative used in the Podospora GLK Explorer.*
