## Supplementary Data S3 for "Graphs of Literature Knowledge produced with LLMs unlock decades of research on the filamentous fungus *Podospora anserina*"

### Supplementary Data File S3

| | |
| --- | --- |
| **Life Cycle, Reproduction and Morphogenesis** | This category encompasses the developmental biology of the fungus. It covers the entire sexual reproduction cycle (mating types, fertilization, fruiting body development, meiosis, and ascospore germination), phenomena that hack this cycle (like meiotic drive), as well as the physical growth and architecture of the fungal organism. This includes hyphal elongation, branching, cellular differentiation, and the spatial dynamics of the mycelial network. |
| **Genomics and Genome Architecture** | This category focuses on the structural organization, content, and plasticity of the fungal genome at a macro level. It includes genome sequencing and annotation, transcriptomics mapping, the study of non-coding regions, repetitive sequences, and the dynamics of mobile genetic elements such as transposons and retrotransposons that shape the genome's architecture over time. |
| **Mitochondria, Energy Metabolism and Aging** | This category is dedicated to cellular senescence and longevity, a field where Podospora anserina is a premier model organism. Articles here explore mitochondrial dynamics (fusion/fission), energy production, oxidative stress (ROS), and quality control mechanisms like mitophagy and mitochondrial proteases. It also covers large-scale metabolic shifts and autophagy related to chronological aging and lifespan extension. |
| **Signal Transduction, Regulation and Stress Response** | This category regroups how the fungal cell senses its external environment and translates these cues into internal biological responses. It covers signaling cascades (like MAP kinases), central transcription factors, and the complex regulatory networks that allow the fungus to adapt to environmental constraints and external stressors (such as oxidative stress, toxins, or nutrient scarcity). |
| **Vegetative Incompatibility and Cell Death** | This category is highly specific to a hallmark phenomenon in fungal biology: allorecognition (the ability to distinguish self from non-self). It groups studies detailing the genetic loci (het genes), the formation and propagation of infectious prion proteins (like HET-s), amyloid folding, and the precise molecular mechanisms that trigger programmed cell death when incompatible fungal networks fuse. |
| **Comparative and Evolutionary Biology** | This category gathers studies looking at the fungus through the lens of evolution and population history. It includes phylogenetic analyses, comparative genomics across different strains or species, natural genetic variation, allele distribution, and experimental evolution aimed at understanding evolutionary parallelisms and adaptation strategies over time. |
| **Host–Pathogen and Symbiotic Interactions** | This category covers the ecological and biological relationships between fungi and other host organisms. It includes the study of symbiotic mechanisms (such as chemical signaling in mycorrhizal associations with plant roots) as well as the molecular arsenal deployed during pathogenic interactions. |
| **Biotechnology and Applied Research** | This category focuses on the practical, industrial, and medical applications derived from fungal biology. It includes the discovery and exploitation of fungal enzymes for biomass degradation (biofuels, nanocellulose), the extraction of secondary metabolites for biopesticides, epigenetic manipulation to discover new natural products, and genetic engineering serving as proofs of concept for future technologies. |
