## Supplementary Data S4 for "Graphs of Literature Knowledge produced with LLMs unlock decades of research on the filamentous fungus *Podospora anserina*": graph_visualization.py

```
import streamlit as st
import os
from dotenv import load_dotenv
from neo4j import GraphDatabase, RoutingControl
from neo4j_viz.neo4j import from_neo4j
from neo4j_viz.streamlit import display_widget

load_dotenv()  # Load environment variables from .env file

# ============================================================
# 1. Neo4j database connection
# ============================================================

# Configure the Streamlit page layout.
st.set_page_config(layout="wide")

# Neo4j database connection parameters.
URI = os.environ.get("NEO4J_URI")
auth = (os.environ.get("NEO4J_USER"), os.environ.get("NEO4J_PASSWORD"))
print(auth)
database = os.environ.get("NEO4J_DATABASE")


# Connect to Neo4j and retrieve all nodes and relationships.
# The undirected MATCH pattern ensures that each relationship
# is returned together with its two connected nodes.
with GraphDatabase.driver(URI, auth=auth) as driver:

    # Check that the database connection is operational.
    driver.verify_connectivity()

    # Retrieve the complete graph structure.
    # RoutingControl.READ indicates that this is a read query.
    result = driver.execute_query(
        "MATCH (n)-[r]-(m) RETURN n, r, m",
        database_=database,
        routing_=RoutingControl.READ
    )


# ============================================================
# 2. Node color definitions
# ============================================================

# Define colors according to node types.
# Document nodes are handled separately because their colors
# depend on their associated research category.
node_colors = {
    "Author": "#57c7e3",
    "Paper": "#57c7e3",
    "Statement": "#aea18b",
    "Entity": "#e4afa4",
    "NormalizedEntity": "#B85C73"
}


# Define a specific color for each document category.
# This allows the user to identify the scientific themes
# represented in the literature graph.
category_colors = {

    "1/7/8 - Life Cycle - Reproduction and Morphogenesis ":
        "#A78BFA",

    "2 - Genomics and Genome Architecture ":
        "#FBD45D",

    "3/4 - Mitochondria - Energy Metabolism and Aging ":
        "#4F86F7",

    "5/6 - Signal Transduction - Regulation and Stress Response ":
        "#5FDCC4",

    "9 - Vegetative Incompatibility and Cell Death ":
        "#F5A65B",

    "10 - Comparative and Evolutionary Biology ":
        "#EE6F6F",

    "11 - Host–Pathogen and Symbiotic Interactions ":
        "#7BD389",

    "12 - Biotechnology and Applied Research ":
        "#F291CE",
}


# ============================================================
# 3. Conversion of Neo4j data into a visual graph
# ============================================================

# Convert the Neo4j query results into a graph object
# compatible with neo4j-viz.
VG = from_neo4j(result)


# ============================================================
# 4. Node styling
# ============================================================

# Iterate over all nodes to assign their visual properties.
for node in VG.nodes:

    # Retrieve the Neo4j labels associated with the node.
    labels = node.properties.get("labels", [])

    # Document nodes:
    # their color represents their scientific category.
    if "Paper" in labels:

        category = node.properties.get("category")

        # Use a default light grey color if the category
        # is not found in the color dictionary.
        node.color = category_colors.get(category, "#E5E5E5")

        # Document nodes are displayed with a larger size.
        node.size = 50

    # Statement nodes.
    elif "Statement" in labels:
        node.color = node_colors["Statement"]
        node.size = 40

    # Entity nodes.
    elif "Entity" in labels:
        node.color = node_colors["Entity"]
        node.size = 30

    # Author nodes.
    elif "Author" in labels:
        node.color = node_colors["Author"]
        node.size = 30

    # NormalizedEntity nodes:
    # larger nodes emphasize normalized scientific concepts
    # in the literature knowledge graph.
    elif "NormalizedEntity" in labels:
        node.color = node_colors["NormalizedEntity"]
        node.size = 70


# ============================================================
# 5. Graph legend
# ============================================================

# Create a legend associating node types with their colors.
# Document nodes are intentionally excluded because their
# colors encode scientific categories rather than node type.
legend = {}

legend["Statement"] = node_colors["Statement"]
legend["Entity"] = node_colors["Entity"]
legend["Author"] = node_colors["Author"]
legend["NormalizedEntity"] = node_colors["NormalizedEntity"]

# Apply and display the legend.
VG.set_legend(nodes=legend)
VG.show_legend(True)


# ============================================================
# 6. Graph rendering and Streamlit display
# ============================================================

# Generate the interactive graph visualization.
# The height parameter controls the visualization height.
widget = VG.render_widget(
    height="900px"
)

# Embed the generated visualization in the Streamlit interface.
# The key provides a unique identifier for the widget.
display_widget(
    widget,
    key="neo4j_graph"
)
```
