## Supplementary Data S4 for "Graphs of Literature Knowledge produced with LLMs unlock decades of research on the filamentous fungus *Podospora anserina*": readme.md

# Interactive Visualization of the Podospora anserina Graph of Literature Knowledge

## Overview

This supplementary code provides a Python script to visualize the *Podospora anserina* Graph of Literature Knowledge (GLK) using [Neo4j](https://neo4j.com/), [Streamlit](https://streamlit.io/) and [neo4j-viz](https://pypi.org/project/neo4j-viz/).

The script retrieves nodes and relationships from a Neo4j database, converts the query results into a graph visualization, and displays the resulting interactive network through a Streamlit web application.

The visualization represents the different types of entities extracted from scientific publications and their relationships, including:

- **Author**: authors associated with scientific publications.
- **Paper**: scientific publications included in the literature graph.
- **Statement**: statements extracted from the scientific literature.
- **Entity**: scientific entities identified in the extracted statements.
- **NormalizedEntity**: normalized concepts used to group equivalent or similar entities.

Paper nodes are colored according to their scientific research category, while other node types are assigned specific colors and sizes.

## Repository contents

| File | Description |
|---|---|
| `graph_visualization.py` | Main Python script for retrieving and visualizing the graph from Neo4j. |
| `README.md` | Documentation and execution instructions. |
| `requirements.txt` | Python dependencies required to run the visualization. |
| `.env.example` | Example of the environment variables required for database connectivity. |


## Requirements

The following software and packages are required:

- Python 3.10 or later.
- Neo4j database containing the GLK.
- Streamlit (v.1.60.0)
- Neo4j Python driver (v.6.2.0).
- neo4j-viz (v.1.8.0).

Install the Python dependencies using:

```bash
pip install -r requirements.txt
```

## Database configuration

The script requires an operational Neo4j database containing the previously constructed Graph of Literature Knowledge.

The connection parameters must be configured before execution:

- **URI**: Bolt connection address of the Neo4j database.
- **Authentication**: Neo4j username and password.
- **Database**: name of the Neo4j database containing the graph.

These parameters should be configured using environment variables (see `.env.example`).

The graph is retrieved using a Cypher query that returns all nodes and relationships:

```cypher
MATCH (n)-[r]->(m)
RETURN n, r, m
```

## Running the visualization

Once the Neo4j database is running and the connection parameters are configured, launch the Streamlit application from the repository directory:

```bash
streamlit run graph_visualization.py
```

Streamlit will start a local web server and provide a URL to access the interactive graph visualization.

## Visualization settings

The script includes two dictionaries to customize the graph appearance:

- `node_colors`: defines the colors associated with each node type.
- `category_colors`: defines the colors associated with the scientific categories of Paper nodes.

Node sizes are also assigned according to node type to improve the readability of the graph.

These parameters can be modified to adapt the visualization to other literature knowledge graphs or scientific domains.

## Reproducibility and dependencies

This script is intended to reproduce the interactive visualization of the literature knowledge graph described in the associated article.

It assumes that the graph has already been constructed and imported into Neo4j. Graph extraction, entity normalization and database construction are therefore not performed by this script.

The complete visualization depends on the availability of the Neo4j database and the Python packages listed in `requirements.txt`.
