## Supplementary Data S5 for "Graphs of Literature Knowledge produced with LLMs unlock decades of research on the filamentous fungus *Podospora anserina*": readme.md

# Graph Analysis Using Neo4j and Cypher

## Overview

This supplementary dataset contains the Cypher scripts used to perform network analysis of the *Podospora anserina* Graph of Literature Knowledge (GLK).

All analyses were performed using Neo4j Browser and the Neo4j Graph Data Science (GDS) library.

The scripts cover the construction of Paper-Paper graph projection, the computation of network statistics, and modularity analysis.

## Repository contents

The directory is organized into three analysis steps:

| Directory | Description |
|---|---|
| `01_graph_statistics/` | Queries used to calculate graph statistics and node degree distributions. |
| `02_graph_projection/` | Cypher queries used to construct projected Paper-Paper graph from shared normalized entities. |
| `03_modularity_analysis/` | Queries used to calculate observed and expected modularity, as well as category-specific contributions on the projected Paper-Paper graph. |

Each `.cypher` file contains the corresponding queries, with comments describing their purpose and relevant parameters.

## Requirements

The following software is required:

- Neo4j (v. 6.2.0) database containing the GLK. 
- Neo4j Graph Data Science (GDS) library (v.2.21.0).
- Neo4j Browser (v.neo4j-browser-2026.11.11+0)

The analyses were performed using the Neo4j database hosting the previously constructed Graph of Literature Knowledge. The Cypher scripts can be executed by copying and pasting them into the Neo4j Browser query editor connected to this database.
## Execution order

For modularity analysis, the scripts should be executed in the following order:

1. **Graph projection:** create the Paper-Paper graph projection required for subsequent analyses.
2. **Modularity analysis:** calculate observed and expected modularity and evaluate the contribution of scientific categories to network structure.


Some queries depend on graph projections or intermediate results generated by previous scripts. The execution order should therefore be preserved.

## Graph projection and parameters

Paper-level networks are constructed from shared NormalizedEntity nodes.

The weight of an edge between two documents corresponds to the number of distinct normalized entities shared by the publications.

Filtering thresholds are specified in the corresponding projection queries and should be preserved to reproduce the reported analyses.

## Reproducibility

The scripts are provided to facilitate the reproduction of the network analyses described in the associated article.

The following conditions are required:

- Access to the Neo4j database containing the GLK.
- Availability of the Neo4j Graph Data Science library.
- Execution of the graph projection queries before running analyses that depend on them.
- Use of the same graph data and analysis parameters as those reported in the article.

Note that GDS graph projections are maintained in memory and may need to be recreated after restarting the database or clearing the projected graphs.
