## Supplementary Data S6 for "Graphs of Literature Knowledge produced with LLMs unlock decades of research on the filamentous fungus *Podospora anserina*": paper_network_visualization.py

```
import streamlit as st
import os
from dotenv import load_dotenv
from graphdatascience import GraphDataScience
from neo4j import GraphDatabase
from neo4j_viz.gds import from_gds


# ============================================================
# 1. Environment configuration
# ============================================================

# Load Neo4j connection parameters from the .env file.
load_dotenv()

URI = os.environ.get("NEO4J_URI")
AUTH = (
    os.environ.get("NEO4J_USER"),
    os.environ.get("NEO4J_PASSWORD")
)

# Configure the Streamlit page layout.
st.set_page_config(layout="wide")


# ============================================================
# 2. Retrieve the projected graph from Neo4j GDS
# ============================================================

# Establish a connection to the Neo4j Graph Data Science server.
gds = GraphDataScience(URI, auth=AUTH)

# Retrieve the previously projected graph containing Document
# nodes connected through shared NormalizedEntity nodes.
G = gds.graph.get("paper_normalizedentity_filtered")

# Convert the GDS graph into a neo4j-viz graph object.
VG = from_gds(gds=gds, G=G)


# ============================================================
# 3. Retrieve document metadata from Neo4j
# ============================================================

# Define the Neo4j driver.
driver = GraphDatabase.driver(URI, auth=AUTH)

# Retrieve the metadata associated with each Document node.
# Neo4j internal node IDs are used to associate database
# documents with nodes in the GDS visualization.
with driver.session(database="neo4j") as session:

    result = session.run("""
        MATCH (d:Paper)
        RETURN id(d) AS id,
               d.doi AS doi,
               d.title AS title,
               d.category AS category
    """)

    # Build a dictionary indexed by Neo4j node ID.
    # Each entry stores the DOI, title and scientific category.
    documents = {
        record["id"]: {
            "doi": record["doi"],
            "title": record["title"],
            "category": record["category"],
        }
        for record in result
    }

# Close the database connection after retrieving the metadata.
driver.close()


# ============================================================
# 4. Define visualization colors
# ============================================================

# Define colors associated with the scientific categories.
# These colors are used to identify the research themes
# represented by the Document nodes.
category_colors = {

    "1/7/8 - Life Cycle - Reproduction and Morphogenesis ":
        "#A78BFA",

    "2 - Genomics and Genome Architecture ":
        "#FBD45D",

    "3/4 - Mitochondria - Energy Metabolism and Aging ":
        "#4F86F7",

    "5/6 - Signal Transduction - Regulation and Stress Response ":
        "#5FDCC4",

    "9 - Vegetative Incompatibility and Cell Death ":
        "#F5A65B",

    "10 - Comparative and Evolutionary Biology ":
        "#EE6F6F",

    "11 - Host–Pathogen and Symbiotic Interactions ":
        "#7BD389",

    "12 - Biotechnology and Applied Research ":
        "#F291CE",
}


# ============================================================
# 5. Color nodes according to scientific categories
# ============================================================

# Iterate over the nodes in the GDS visualization.
for node in VG.nodes:

    # Retrieve the corresponding document metadata.
    document = documents.get(node.id)

    if document is not None:

        category = document["category"]

        # Assign a color according to the document category.
        # Use light grey if the category is not in the dictionary.
        node.color = category_colors.get(
            category,
            "#E5E5E5"
        )

        # Display the DOI and publication title as the node caption.
        node.caption = (
            f"{document['doi']}\n"
            f"{document['title']}"
        )


# ============================================================
# 6. Display relationship weights
# ============================================================

# Display the weight of each relationship as its caption.
# The weight represents the number of shared normalized entities
# connecting the two documents in the projected graph.
for edge in VG.relationships:

    edge.caption = f"{edge.properties.get('weight', 0)}"

# ============================================================
# 7. Configure and display the graph legend
# ============================================================

# The active legend represents scientific research categories.
legend = {
    category: color
    for category, color in category_colors.items()
}

VG.set_legend(nodes=legend)
VG.show_legend(True)


# ============================================================
# 8. Render the interactive graph in Streamlit
# ============================================================

# Render the graph as an HTML visualization.
# Embed the resulting HTML content in the Streamlit application.
st.iframe(
    VG.render(
        width="100%",
        height="700px",
    ).data,
    height=700,
)
```
