## Supplementary Data S6 for "Graphs of Literature Knowledge produced with LLMs unlock decades of research on the filamentous fungus *Podospora anserina*": readme.md

# Paper-Paper Network Visualization

## Overview

This supplementary code provides a Python script to visualize the Paper-level projected network of the *Podospora anserina* Graph of Literature Knowledge (GLK), using [Neo4j Graph Data Science (GDS)](https://neo4j.com/product/graph-data-science/), [neo4j-viz](https://pypi.org/project/neo4j-viz/) and [Streamlit](https://streamlit.io/).  
This projection represents a simplified network containing only “Papers” nodes. These nodes are connected to another only if they mention at least one common normalized entity. 

The script retrieves a previously projected graph from Neo4j GDS and generates an interactive network visualization.

In this network:
- **Nodes** represent scientific publications (*Paper* nodes).
- **Edges** represent connections between papers based on shared normalized entities.
- **Edge weights** indicate the number of shared normalized entities connecting two papers.

Each paper is colored according to its predefined scientific research category. The DOI and publication title are displayed as node captions, while edge captions indicate the corresponding relationship weights.

## Repository contents

| File | Description |
|---|---|
| `paper_network_visualization.py` | Main Python script for retrieving and visualizing the projected document network. |
| `README.md` | Documentation and execution instructions. |
| `requirements.txt` | Python dependencies required to run the visualization. |
| `.env.example` | Example of the environment variables required for database connectivity. |

## Requirements

The following software and packages are required:
- Python 3.10 or later.
- Neo4j database containing the GLK.
- Streamlit (v.1.60.0)
- Neo4j Python driver (v.6.2.0).
- neo4j-viz (v.1.8.0).
- Neo4j Graph Data Science (GDS) (v.1.22)
- python-dotenv (v.1.2.2)


Install the Python dependencies using:

```bash
pip install -r requirements.txt
```

## Database configuration

The script requires an operational Neo4j database with the Graph Data Science library installed.

It assumes that the following projected graph is already available (see [03_graph_analysis/02_graph_projection]()):

`paper_normalizedentity_filtered`

This graph contains paper nodes connected according to the number of shared NormalizedEntity nodes between pairs of papers.

The script retrieves the DOI, title and scientific category associated with each publication directly from Neo4j.

Connection parameters are loaded from a `.env` file:

```text
NEO4J_URI=bolt://localhost:7689
NEO4J_USER=neo4j
NEO4J_PASSWORD=your_password
```

The `.env` file must be configured locally and should not be included in the public repository.

## Running the visualization

Once the Neo4j database is running, the projected graph is available and the environment variables are configured, launch the application using:

```bash
streamlit run paper_network_visualization.py
```

Streamlit will start a local web server and provide a URL to access the interactive network visualization.

## Visualization settings

The script defines a color palette through the `category_colors` dictionary.

Each publication is assigned a color corresponding to its scientific research category. A default light grey color is used if a category is not present in the dictionary.

Node captions display the DOI and publication title, while edge captions display the number of shared normalized entities.

The graph is rendered as an interactive HTML visualization embedded in the Streamlit application.

## Reproducibility and dependencies

This script is intended to reproduce the interactive visualization of the Paper-Paper projected graph described in the associated article.

It assumes that the graph of literature knowledge and the Paper-Paper projected graph have already been constructed and imported into Neo4j. Graph extraction, entity normalization and database construction are therefore not performed by this script.

The complete visualization depends on the availability of the Neo4j database and the Python packages listed in `requirements.txt`.
